# Wnt/β-catenin signaling regulates osteocyte dendritic architecture and intercellular connectivity

**DOI:** 10.64898/2026.12.01.770417

**Authors:** Shinnosuke Kusano, Toshihiro Inubushi, Jun-Ichi Sasaki, Deyang Wu, Hiroshi Kurosaka, Satoshi Imazato, Hiroshi Kamioka, Takashi Yamashiro

## Abstract

Osteocytes form an extensive dendritic network that coordinates bone remodeling, yet the molecular mechanisms governing its organization remain incompletely understood. Here we show that conditional deletion of β-catenin using *Dmp1-Cre* reduces osteocyte dendrite number and length in mouse calvarial and femoral bone. In calvarial osteocytes, these abnormalities are accompanied by altered connexin 43 localization and reduced intercellular dye transfer. Genetic and pharmacological manipulation of Wnt/β-catenin signaling in osteocyte-enriched cells cultured in three-dimensional collagen matrices reveals differential effects on dendrite number and length. Transcriptomic analysis identifies *Vip*, encoding vasoactive intestinal peptide (VIP), as a candidate β-catenin-responsive gene. Both VIP and a Rac/Cdc42 activator ameliorate dendritic elongation defects in β-catenin-deficient cultures without significantly restoring dendrite number. VIP stimulation also increases Cdc42-GTP immunoreactivity. These findings establish a role for β-catenin in osteocyte network architecture and implicate VIP-responsive Cdc42 signaling as a candidate mechanism regulating dendritic elongation.

## Introduction

Osteocytes constitute approximately 90–95% of bone cells (1)and are characterized by numerous dendritic processes extending throughout the mineralized matrix (2, 3). These stellate cells reside within lacunae and extend their projections into canaliculi, forming an extensive network throughout bone (4, 5). This lacunocanalicular network provides a structural framework for intercellular communication and the exchange of signaling molecules, enabling osteocytes to coordinate local and tissue-level responses to changes in their extracellular environment (5–7). Gap junctions containing connexin 43 (Cx43) contribute to intercellular communication within the osteocyte network and play important roles in maintaining bone homeostasis (8, 9).

Osteocytes regulate skeletal remodeling by integrating mechanical and biochemical signals and communicating with osteoblasts and osteoclasts (10–12). Through the production of regulatory molecules, including RANKL, OPG, and sclerostin, osteocytes influence the balance between bone formation and resorption (13–17). Beyond their established roles in regulating bone turnover, osteocytes possess a highly specialized dendritic architecture that is thought to contribute to their ability to detect extracellular stimuli and coordinate responses across the bone matrix (7, 18). However, the molecular mechanisms governing osteocyte dendritic architecture and intercellular connectivity remain incompletely understood (7, 19).

Canonical Wnt/β-catenin signaling is a central regulator of skeletal development and bone homeostasis (20–24). Activation of this pathway stabilizes β-catenin and promotes its nuclear accumulation, where it regulates TCF/LEF-dependent transcription (25). Genetic studies involving low-density lipoprotein receptor-related protein 5 (LRP5) established the importance of Wnt signaling in controlling bone mass (20, 21). β-catenin also contributes to osteoblast differentiation and maturation (22). Conditional deletion of *Ctnnb1* in *Dmp1-Cre*-targeted osteogenic cells, including osteocytes and late osteoblasts, results in severe osteopenia and increased bone resorption, whereas enhanced β-catenin signaling promotes bone formation and increases bone mass (24). Osteocyte-derived Wnt ligands, including Wnt1, further contribute to the regulation of osteoblast activity and skeletal homeostasis (26).

Wnt/β-catenin signaling has also been implicated in the skeletal response to mechanical loading. Mechanical loading reduces osteocytic sclerostin expression (27), and genetic studies have demonstrated that β-catenin signaling in *Dmp1-Cre*-targeted cells contributes to skeletal adaptation to mechanical loading (28, 29). Although these studies have established the importance of β-catenin in skeletal homeostasis and load-responsive bone remodeling, its contribution to the structural organization of osteocyte networks remains less well defined. Abnormal osteocyte dendritic morphology and connectivity have been reported in skeletal disorders, including osteoporosis, osteoarthritis, and osteogenesis imperfecta (7, 30, 31), highlighting the biological relevance of osteocyte network architecture. However, whether β-catenin signaling regulates osteocyte dendrite number and length and how alterations in dendritic architecture relate to intercellular connectivity remain unclear.

Recent studies have identified the transcription factor Sp7 and its downstream effector osteocrin as important regulators of osteocyte maturation and dendritic organization (30). Although these findings have provided important insights into osteocyte dendritic morphogenesis, whether β-catenin signaling regulates osteocyte dendrite number and length and how alterations in dendritic architecture relate to intercellular connectivity remain unclear (7, 19).

Osteocyte dendritic processes contain actin-rich cytoskeletal structures whose organization is essential for their morphology (7, 19). Recent studies have implicated mechanosensitive channels, including TRPV4, and small GTPases such as Cdc42 in the regulation of osteocyte cytoskeletal dynamics and dendritic extension (32). Given its established role in actin remodeling and cellular protrusion dynamics (33, 34), Cdc42 represents a plausible candidate mediator of β-catenin-associated dendritic regulation. However, whether Cdc42-associated signaling contributes to this regulation and which extracellular signaling factors might participate in this process remain unresolved.

Here, we investigated how β-catenin signaling contributes to osteocyte dendritic organization and intercellular connectivity using *Dmp1-Cre*-mediated *Ctnnb1* conditional knockout mice and three-dimensional (3D) collagen culture system using cells isolated from osteocyte-enriched calvarial fractions. We examined osteocyte morphology in both calvarial and femoral bone and assessed Cx43 distribution and intercellular dye transfer. By integrating transcriptomic and functional analyses, we further investigated the involvement of Cdc42-associated signaling in dendritic elongation and examined the effects of vasoactive intestinal peptide (VIP), a candidate β-catenin-responsive factor, on dendritic morphology and Cdc42-GTP immunoreactivity. Together, these approaches were designed to clarify the contribution of β-catenin-associated signaling to osteocyte network organization and to identify candidate molecular mechanisms underlying dendritic elongation.

## Materials and methods

### Ethics statement

All animal procedures were conducted in accordance with institutional and national guidelines and were approved by the Animal Care and Use Committee of Osaka University Graduate School of Dentistry (Approval Nos. 04263 and 29-024-0). Mice were housed under standard specific-pathogen-free conditions with ad libitum access to food and water. Investigators were blinded to genotype during experiments and analyses whenever feasible. Data were pooled across sexes for the main analyses because no sex-by-genotype interaction was detected for the primary endpoints in pilot analyses. No unexpected adverse events occurred in any experimental group, and no protocol modifications were required.

### Animals

A conditional *Ctnnb1* allele (*Ctnnb1^flox^*) and *Dmp1-Cre* mice were obtained from The Jackson Laboratory (IDs: 23047) and maintained on a C57BL/6 background. *Dmp1-Cre*-mediated conditional β-catenin knockout mice (*Dmp1-Cre;Ctnnb1^f/f^*, referred to as *Dmp1-Ctnnb1^CKO^*) were generated by crossing *Dmp1-Cre* with *Ctnnb1^f/f^*. Littermate controls were *Ctnnb1^f/f^* or *Ctnnb1^f/w^* mice lacking the *Dmp1*-Cre transgene. Wild-type C57BL/6J mice were used as the source of cells for adenoviral transduction experiments, pharmacological manipulation of Wnt and cytoskeletal signaling, VIP treatment, and immunofluorescence-based assessment of Cdc42-GTP, as specified in the corresponding figure legends. Genotyping was performed by PCR using standard protocols. Both male and female mice were included in all experiments. Because no sex-by-genotype interaction was detected for the primary endpoints in pilot analyses, data were pooled across sexes for the main analyses. Animals were allocated to experimental groups based on genotype, with littermate controls used whenever possible; no formal randomization procedure was applied. All mice were group-housed (3–5 animals per cage) in a specific-pathogen-free facility under controlled environmental conditions (12-h light/dark cycle, temperature 22–24 °C, humidity 40– 60%). Animals were healthy, immunocompetent, and free of known infections at the time of experimentation, and had ad libitum access to standard laboratory chow (CE-2; CLEA Japan, Tokyo, Japan) and autoclaved tap water. Bedding and cages were maintained according to institutional husbandry protocols. Mice were euthanized by CO₂ inhalation.

### Micro-Computed Tomography (Micro-CT)

Whole heads and femora from 8-week-old *Dmp1-Ctnnb1^CKO^* mice and littermate controls, as well as femora from 2- and 4-week-old wild-type mice, were fixed in 4% paraformaldehyde (PFA) in PBS overnight at 4°C and scanned using a cone-beam micro-CT system (R_mCT2; Rigaku, Japan) at 90 kV and 200 µA with a 5 µm isotropic voxel size. Volumes were reconstructed in VGStudio MAX 2.2 (Volume Graphics, Germany). Mineralized bone was segmented using Otsu’s global thresholding in ImageJ after density calibration within anatomically matched regions of interest (ROIs). All micro-CT scans of calvariae and femora were acquired and reconstructed under identical imaging conditions.

To assess age-associated changes in femoral geometry, transverse micro-CT images of femora from control mice at 2, 4, and 8 weeks of age and from *Dmp1*-*Ctnnb1*^CKO^ mice at 8 weeks of age were analyzed. Femoral cross-sectional geometry was evaluated at three predefined anatomical locations along the femoral shaft (Points A, B, and C), as illustrated in Figure 2A. The major and minor axes of each femoral cross-section were measured using 3D Slicer software (version 5.8.1). The ellipticity index was calculated as the ratio of the major axis length to the minor axis length. Higher values indicate a more elliptical cross-sectional shape, whereas values approaching 1.0 indicate a more circular shape.

### Histology

After overnight fixation in 4% paraformaldehyde (PFA) at 4 °C, bone samples were thoroughly rinsed with PBS and cryoprotected in graded sucrose solutions (10–30%) without decalcification. The tissues were then embedded in O.C.T. compound (Tissue-Tek; Sakura Finetek, Japan) and sectioned at 8 µm using a cryostat (CM1950; Leica, Germany) to obtain undecalcified frozen sections for von Kossa staining.

For tartrate-resistant acid phosphatase (TRAP) staining and double bone labeling analysis, undecalcified frozen sections were prepared using Kawamoto’s film method. After PFA fixation, bones were embedded in SCEM compound (Section-Lab, Japan) and sectioned at 10 µm using a cryostat. The sections were transferred onto glass slides and air-dried prior to staining or fluorescence imaging.

### Orientation Analysis and FFT-Based Anisotropy Quantification

Osteocyte lacunar orientation and cortical anisotropy were quantified from high-resolution bone images. Raw bright-field or confocal images were converted to grayscale and normalized to 0–1 intensity. A downsampled working copy was processed using contrast-limited adaptive histogram equalization (CLAHE; FAST mode in imagerExtra), followed by Otsu thresholding and morphological operations to generate a tissue mask. High-intensity connected components were removed as lumen, and the remaining tissue–lumen region defined the ROI. Within the ROI, line-like structures were enhanced using Frangi vesselness filtering. Undirected principal orientations were estimated using a structure tensor. To restrict sampling to robust line structures, percentile-based thresholds were applied to the vesselness and coherency maps (typically vesselness ≈ P70 and coherency ≈ P60; empirically optimized for the dataset) to generate a line-structure mask, which was then skeletonized for orientation sampling. Orientation distributions were summarized as rose plots with 24 bins spanning 0–180° (angles measured counterclockwise from the horizontal). In parallel, a 2D FFT power spectrum was computed from the ROI. Power values within an annulus spanning 20–95% of the frequency radius were aggregated into 36 angular bins and normalized to generate an angular power curve. The FFT-based anisotropy index was calculated as the ratio of maximum to minimum angular power, providing a global, frequency-domain complement to the local tensor-based orientation estimates. All analyses were implemented in R (imager, imagerExtra, autothresholdr, dplyr, ggplot2, circular) with PNG/SVG export.

### Cortical Density Visualization

Osteocyte lacunar density and spatial heterogeneity were visualized using multi-scale blob detection combined with kernel density estimation (KDE). Images were converted to 8-bit grayscale, normalized, and segmented using Otsu thresholding with hole filling. The ROI was defined as the whole tissue (“full”) or an inward-eroded rim (rim_px = 10; 1 px ≈ 0.25 µm), optionally refined by a binary mask. To reduce edge artifacts, a feathered boundary weight was applied (feather_px = 8). Canaliculi were enhanced by pre-filtering, and lacunar centers were identified by multi-scale Laplacian-of-Gaussian (LoG) blob detection configured to detect dark voids (bright = False; min_sigma = 1.6, max_sigma = 6.5, num_sigma = 12; threshold = 0.15; overlap = 0.3). Blob centers within the ROI were accumulated as point coordinates. Point distributions were smoothed by multi-scale KDE (σ = 8, 14, 22 px; weights = 0.40, 0.35, 0.25) and normalized within each ROI. Density maps were γ-corrected (γ = 0.7) and visualized as heatmaps using the Turbo colormap with bicubic interpolation on a black background (2nd–98th percentile range). Outputs included the density heatmap, blob overlay, histogram, and CSV files of lacunar center coordinates. All figures were rendered at 600 dpi using Python 3 (NumPy, OpenCV-headless, scikit-image, SciPy, Matplotlib, Pandas).

### Von Kossa staining

Mineral deposition in undecalcified frozen sections (8 µm) of calvaria was visualized by von Kossa staining. Sections were incubated with 5% silver nitrate under ultraviolet (UV) illumination for 30 min at room temperature, rinsed, treated with 5% sodium thiosulfate for 5 min, counterstained with hematoxylin (3 min), and mounted (MGK-S; Matsunami Glass, Japan). Mineralized areas appeared black with blue nuclei. Negative controls (no UV or no AgNO₃) were included.

### Tartrate-resistant acid phosphatase (TRAP) staining

TRAP activity was detected on frozen sections using a commercial kit (Cosmo Bio, Japan) according to the manufacturer’s instructions. Briefly, sections were incubated with naphthol AS-BI phosphate substrate and Fast Red Violet LB salt at 37 °C for 60 min, counterstained with methyl green (30 s), and mounted in aqueous medium. Multinucleated TRAP-positive osteoclasts were counted within defined ROIs.

### Fluorescent double bone labeling

Dynamic bone formation was assessed by sequential labeling with calcein (10 mg/kg) and alizarin red S (30 mg/kg). Calvaria and femora received labels at 3-day intervals; maxillary first molars at 5-day intervals. Mice were euthanized 2 days after the final injection. Undecalcified sections were prepared using Kawamoto’s film method and examined using a Keyence BZ-X700 fluorescence microscope (Keyence, Japan). Mineral apposition rate (MAR) and bone formation rate per bone surface (BFR/BS) were determined within standardized ROIs using ImageJ. MAR was calculated by dividing the mean inter-label distance by the interval between fluorochrome administrations. BFR/BS was calculated from MAR and the proportion of mineralizing bone surface (MS/BS).

### Villanueva Bone Staining

Mouse femoral samples were collected after euthanasia, and the femur was dissected with the surrounding soft tissues preserved. Immediately after dissection, the samples were immersed in an ample volume of 70% ethanol and stored in a cool, dark environment. Following fixation, sample processing—including dehydration, infiltration, and embedding in methyl methacrylate (MMA) resin was performed by Ito Bone Research Laboratory (Japan). Embedded blocks were sectioned at 10 µm thickness using a microtome equipped for MMA resin.

For Villanueva bone staining, sections were immersed in Villanueva bone stain at room temperature for 12 h. Following staining, sections were rapidly dehydrated through graded ethanol, cleared in xylene, and coverslipped with a resin-based mounting medium. The Villanueva stain differentially colors calcified bone matrix (blue-green) and osteoid or unmineralized matrix (red), enabling assessment of bone formation and mineralization.

### Fluorescence staining and immunostaining of calvarial and femoral osteocytes

Calvariae were collected at postnatal day 0 (P0), and femora were collected at 8 weeks of age from control and *Dmp1-Ctnnb1^CKO^* mice, respectively. Bone samples were fixed in 4% PFA overnight at 4 °C and decalcified in OSTEOSOFT (24 h, room temperature). After removal of the periosteum and surrounding soft tissues, calvariae were prepared for whole-mount staining, whereas femora were prepared as 8 µm-thick frozen sections. Samples were permeabilized in PBS containing 0.3% Triton X-100 and stained with Alexa Fluor 594-phalloidin (1:100) and DAPI (1:200) for 48 h at 4 °C to visualize osteocyte dendritic processes and nuclei, respectively.

For connexin 43 (Cx43) immunostaining of control and *Dmp1-Ctnnb1^CKO^* calvariae, additional permeabilization with 0.5% saponin (30 min) and blocking with 5% goat serum in PBS containing 0.3% Triton X-100 (30 min) were performed. Samples were subsequently incubated with a rabbit anti-Cx43 primary antibody (1:100; catalog no. ab11370, Abcam) overnight at 4 °C, followed by incubation with an Alexa Fluor 488-conjugated donkey anti-rabbit IgG (H+L) secondary antibody (1:500, catalog no. A21206, Invitrogen) for 24 h. Samples were mounted using Dako Fluorescence Mounting Medium (Agilent, USA) and imaged using a Leica SP8 LIGHTNING confocal microscope (Leica, Germany) or a Keyence BZ-X700 fluorescence microscope (Keyence, Japan).

### Morphometric analysis of osteocyte dendrites and intercellular contacts *in vivo*

Osteocyte dendritic morphology was assessed using phalloidin-stained images of calvarial and femoral bone. Dendrite number and mean dendrite length per cell were quantified using ImageJ (NIH). Dendrite numbers were counted manually by visual inspection, whereas dendrite lengths were determined by manually tracing individual dendrites using the segmented line tool in ImageJ. Dendritic processes were identified based on their continuity with the osteocyte cell body. For femoral morphometric analyses, at least 10 osteocytes were analyzed per mouse within defined cortical ROIs, with three mice per genotype. Individual osteocyte measurements obtained from the three mice per genotype were pooled for statistical analysis. Apparent osteocyte–osteocyte and osteoblast–osteocyte connections were quantified from fluorescence images based on morphologically identifiable contacts between cellular processes. The numbers of animals and cells analyzed are specified in the corresponding figure legends.

### Fluorescence recovery after photobleaching (FRAP)

Calvariae from P5 control and *Dmp1-Ctnnb1^CKO^* mice were dissected, and the periosteum was removed. Samples were incubated with 1 mg/mL calcein-AM in α-MEM (37 °C, 1 h, 5% CO₂), washed, and equilibrated in α-MEM supplemented with 2% fetal bovine serum (FBS, 45 min). Single osteocytes were selected as ROIs (∼2–3 µm radius). Pre-bleach images were acquired at low laser power (AOTF = 1%, 40× oil, NA 1.35, zoom ×2), followed by three bleach pulses at high power (AOTF = 100%, zoom ×40). Recovery was recorded every 30 s for 300 s under pre-bleach settings. Intensities were background-subtracted and normalized to pre-bleach fluorescence intensity (F/F₀). Mobile fraction and half-time (t½) were obtained by single-exponential fitting (GraphPad Prism). Fluorescence recovery was used as a readout of intercellular dye transfer within the osteocyte network. Image processing and quantitative analyses were performed using ImageJ/Fiji and GraphPad Prism 8.

### Isolation of osteocyte-enriched calvarial cells and three-dimensional collagen culture

Calvariae were harvested from postnatal day 7 (P7) *Dmp1-Ctnnb1^CKO^* (*Dmp1-Cre; Ctnnb1^f/f^*) and control (*Ctnnb1^f/f^ or Ctnnb1^f/w^*) mice. For adenoviral transduction experiments, calvariae were harvested from P7 wild-type C57BL/6J mice. After removal of soft tissues, calvariae were sequentially digested in PBS containing 1 mg/mL trypsin (Sigma-Aldrich, USA) at 37 °C for 10 min (three times), followed by digestion in PBS containing 2 mg/mL type II collagenase (Worthington, USA) at 37 °C for 20 min. Collagenase digestion was repeated several times until no further cell release was observed. The cell suspension obtained from the third digestion was filtered through a 40 μm strainer and used for 3D collagen culture.

To prepare the collagen gel, Cellmatrix Type I-A (Nitta Gelatin Inc., Japan) was mixed on ice with 10× MEM–Hanks buffer and neutralization buffer (8:1:1 ratio) to yield a final collagen concentration of 2.4 mg/mL at pH 7.4. The isolated cells were suspended in the neutralized collagen mixture before polymerization. The cell-containing collagen mixture (200 μL per well) was transferred to 35 mm glass-bottom dishes (Matsunami, Japan) and allowed to polymerize at 37 °C for 45 min, thereby embedding the cells within a three-dimensional collagen matrix. Following polymerization, α-MEM supplemented with 10% FBS and 1% penicillin–streptomycin (Sigma-Aldrich, USA) was added, and the cultures were maintained at 37 °C in a humidified atmosphere containing 5% CO₂.

The obtained cell population likely contained osteoblasts, osteocyte precursors, and osteocytes, and is therefore referred to as an “osteocyte-enriched fraction.” When embedded within the 3D collagen matrices, only a subset of cells exhibited typical osteocytic morphology characterized by spherical cell bodies with multiple fine dendritic processes. For morphometric analyses, all cells within randomly selected microscopic fields were imaged without pre-selection, and osteocyte-like cells were operationally defined as cells possessing at least three dendritic processes, each extending more than 5 μm from the cell body, using a modified version of previously described morphological criteria (2, 3). The minimum process length was reduced from 10 to 5 μm to minimize the exclusion of shortened dendritic processes associated with β-catenin deficiency. Quantitative morphometric analyses were restricted to cells meeting these criteria.

### Immunofluorescence staining for osteocyte identification (E11/gp38)

To support the osteocyte-like identity of dendrite-bearing cells embedded within 3D collagen matrices, immunofluorescence staining was performed using E11/gp38 (podoplanin) as an osteocyte-associated marker. Cells were fixed with 4% PFA for 15 min at room temperature, permeabilized with PBS containing 0.3% Triton X-100, and blocked with 4% bovine serum albumin (BSA; FUJIFILM Wako, Japan) in PBS. Samples were incubated overnight at 4 °C with a rat anti-mouse E11/gp38 primary antibody (1:100; catalog no. D321-3, MBL, Japan) diluted in PBS containing 1% BSA and 0.3% Triton X-100. After washing, cells were incubated with an Alexa Fluor 488–conjugated donkey anti-rat IgG (H+L) secondary antibody (1:250, catalog no. A21208, Invitrogen) for 2 h at room temperature. F-actin was visualized by phalloidin staining, and nuclei were counterstained with DAPI. Fluorescence images were acquired using a BZ-X700 fluorescence microscope (Keyence, Japan) under identical imaging conditions. E11/gp38 immunoreactivity was selectively detected in cells exhibiting dendritic morphology, whereas non-dendritic cells were consistently negative. This staining pattern was used to support the osteocyte identity of dendrite-bearing cells analyzed in this study.

### Drug treatment, imaging, and quantitative analysis

Cells were embedded within type I collagen gels at a density of 1 × 10⁴ cells per gel and cultured at 37 °C in a humidified atmosphere containing 5% CO₂. On the following day, cells were treated with lithium chloride (LiCl; 1 mM; FUJIFILM Wako, Japan), IWP-2 (10 μM; Selleck Chemicals, USA), ZCL278 (10 μM; Selleck Chemicals, USA), Rac/Cdc42 Activator II (0.1 U/mL; Cytoskeleton, Inc., USA), Y-27632 (10 μM; Selleck Chemicals, USA), YM-254890 (1 μM; FUJIFILM Wako, Japan), or recombinant VIP (5 nM; MedChemExpress, USA). ZCL278 was used as a pharmacological inhibitor of Cdc42-associated signaling based on previous studies demonstrating its effects on Cdc42-mediated cytoskeletal dynamics and neuronal branching (35). Rac/Cdc42 Activator II was used to stimulate receptor-mediated signaling associated with Rac and Cdc42 activation. All compounds were dissolved in DMSO, except for LiCl and VIP, which were dissolved in aqueous solvents. The final DMSO concentration was adjusted to 0.1% in all groups. Vehicle control cultures received the corresponding solvent alone. Cells were cultured for an additional 2 days without medium change. After treatment, cells were fixed with 4% PFA for 15 min at room temperature. Actin filaments were visualized using Alexa Fluor™ 594–phalloidin (1:100; Invitrogen, USA), and nuclei were counterstained with DAPI. Fluorescence images were acquired using a BZ-X700 microscope under identical exposure settings. Osteocyte dendritic processes were analyzed using ImageJ with the Simple Neurite Tracer plugin. The primary morphometric parameters were dendrite number per cell and mean dendrite length per cell. Analyses were restricted to osteocyte-like cells meeting the predefined morphological criteria described above. All image quantifications were performed by a blinded investigator. Each experiment was repeated with independently isolated cells from at least three mice (biological replicates), and three to five fields per sample were analyzed.

### Adenoviral transduction of osteocyte-enriched cells

Primary osteocyte-enriched cells were isolated from P7 wild-type C57BL/6J mice by enzymatic digestion, as described above. Cells were infected using adenoviruses purchased from VectorBuilder (China). For β-catenin knockdown, two different shRNA-expressing adenoviruses targeting distinct sequences of mouse *Ctnnb1* (*pAV[shRNA-EGFP-U6]-mCtnnb1-shRNAs*) were applied in separate experiments. For β-catenin overexpression, cells were infected with *pAV[Exp-EGFP-CMV]-Human CTNNB1(S33Y)-FLAG*, which encodes a constitutively active mutant form of human β-catenin. As a control, cells were infected with a scrambled shRNA-expressing adenovirus (*pAV[shRNA-EGFP-U6]-Scramble-shRNA*). Adenoviral transduction was performed at a multiplicity of infection (MOI) of 5 for all experimental groups. Following transduction, cells were embedded within three-dimensional type I collagen matrices as described above and cultured for 72 h in α-MEM supplemented with 10% FBS and 1% penicillin–streptomycin at 37 °C in a humidified atmosphere containing 5% CO₂. For morphometric analysis, cells were fixed in 4% PFA for 15 min and stained with Alexa Fluor™ 594-phalloidin (Invitrogen, USA) to visualize osteocyte processes. Fluorescence images were acquired using a BZ-X700 fluorescence microscope. Dendrite number and mean dendrite length per cell were quantified as described above. For transcriptomic analysis, total RNA was extracted as described below and subjected to RNA sequencing (RNA-seq) followed by bioinformatic analysis.

### Immunofluorescence-based assessment of Cdc42-GTP

To assess VIP-associated changes in Cdc42-GTP immunoreactivity, primary osteocyte-enriched cells isolated from wild-type C57BL/6J mice were embedded within 3D collagen matrices as described above. Cultures were stimulated with recombinant VIP (5 nM; MedChemExpress, USA) for 0, 10, or 20 min. Following stimulation, cells were fixed with 4% PFA for 15 min at room temperature, permeabilized with PBS containing 0.3% Triton X-100, and blocked with 4% bovine serum albumin (BSA; FUJIFILM Wako, Japan) in PBS. Samples were incubated with an antibody recognizing GTP-bound Cdc42 (1:100, catalog no. 26905, NewEast Bioscience, China), followed by incubation with an Alexa Fluor 488–conjugated donkey anti-mouse IgG (H+L) secondary antibody (1:250, catalog no. A21202, Invitrogen) for 2 h at room temperature. F-actin was visualized by phalloidin staining. Fluorescence images were acquired using a BZ-X700 fluorescence microscope under identical acquisition settings across experimental conditions. Cdc42-GTP fluorescence intensity was quantified in individual osteocyte-like cells using ImageJ. Regions of interest (ROIs) were manually defined along the outlines of cell bodies based on phalloidin staining, excluding dendritic processes. The mean Cdc42-GTP fluorescence intensity within each ROI was measured, and background fluorescence intensity measured in cell-free regions was subtracted from the mean fluorescence intensity of each cell body. Background-corrected mean fluorescence intensities were used for quantitative analysis without further normalization. Because of the limited yield of primary osteocyte-enriched cells, Cdc42-GTP was assessed using an immunofluorescence-based approach rather than a biochemical affinity pull-down assay. The measured fluorescence intensity was used as a readout of relative Cdc42-GTP immunoreactivity and does not represent the ratio of GTP-bound to total cellular Cdc42. Negative controls included samples incubated with the secondary antibody alone, without the primary antibody, and unstained samples incubated with neither primary nor secondary antibodies to assess nonspecific secondary antibody binding and intrinsic autofluorescence, respectively.

### RNA extraction and qPCR analysis

Total RNA was extracted using the RNeasy Mini Kit (Qiagen, Germany) and reverse transcribed into cDNA with oligo(dT) primers and reverse transcriptase (Takara Bio, Japan), as previously described (36). For quantitative real-time PCR, cDNA was amplified using SYBR Green PCR Master Mix (Takara Bio, Japan). Data acquisition and analysis were performed on a StepOne Real-Time PCR System with StepOne Software, version 2.1 (Applied Biosystems, Spain). Expression levels of the target genes (*Sost*, *Ocn*, *Phex*, *Dmp1* and *Ctnnb1*) were normalized to Gapdh as an internal control. Primer sequences for mouse genes are provided in Supplementary Table 1.

### RNA sequencing and bioinformatic analysis

Total RNA was extracted using RNeasy Mini Kit (Qiagen, Germany), and RNA integrity was assessed using an Agilent 2100 Bioanalyzer (Agilent Technologies, USA). Only samples with an RNA integrity number (RIN) > 7.0 were used for library preparation. RNA-seq libraries were prepared using the TruSeq Standard mRNA Library Preparation Kit v2 (Illumina, USA) and libraries were size-selected and purified using AMPure XP beads (Beckman Coulter, USA) as previously reported (37). Paired-end 150-bp reads were sequenced on a NovaSeq 6000 platform (Illumina).

Raw sequence reads were trimmed and quality-checked using FastQC. Reads were aligned to the mouse reference genome (GRCm38/mm10) using HISAT2. Gene expression was quantified using featureCounts, and differentially expressed genes (DEGs) were identified using DESeq2 with standard normalization and dispersion estimation. Genes with a Benjamini–Hochberg adjusted p-value (FDR) < 0.05 and absolute log2 fold change > 1 were considered significant. All samples were processed in a single batch; no batch correction was applied. Visualization of DEG results (volcano plots, heatmaps) was performed using R (ggplot2, pheatmap) and Olvtool (Olvtool Inc.). Gene Ontology (GO) enrichment analysis was conducted using the Database for Annotation, Visualization and Integrated Discovery (DAVID) Bioinformatics Resources (Sherman et al., 2022, Huang et al., 2009) with an expressed-gene background set. Functional annotation clustering was performed using default settings, and terms with p < 0.05 were reported. Sequencing data have been deposited in the ZENDO database (https://zenodo.org/records/18216796) and publicly available.

### Statistics and reproducibility

No statistical methods were used to predetermine sample size. Statistical analyses were performed using GraphPad Prism 8 (GraphPad Software, USA). Student’s two-tailed t-test, one-way ANOVA followed by Tukey post hoc tests, or two-way ANOVA with Šidák post hoc tests were used as appropriate. A p-value < 0.05 was considered statistically significant. Data are presented as mean ± SD. The experimental unit was a single animal for all *in vivo* analyses and a single cell for *in vitro* morphometric analyses, unless otherwise stated. Representative images are shown, and each analysis was performed on at least three mice per genotype. Immunostaining experiments were repeated at least three times. For other assays, the numbers of biological replicates, animals, or cells are provided in the text. No randomization was used to allocate experimental units, and no exclusion or inclusion criteria were applied; all mutant mice were included in the analyses. Confounding factors were not controlled. The primary outcomes were osteocyte dendrite number and length, lacunar organization, and bone formation parameters, while secondary outcomes included gene expression and signaling pathway analyses. No unexpected adverse events occurred in any experimental group, and no protocol modifications were required. Detailed statistical results, including test statistics, degrees of freedom, exact P values, effect estimates, and confidence intervals, are provided in the accompanying Source Data file.

## Results

### β-Catenin deficiency alters bone remodeling and osteocyte organization

To investigate the role of Wnt/β-catenin signaling in osteocytes *in vivo*, we generated conditional *Ctnnb1* knockout mice (*Dmp1-Ctnnb1^CKO^*), in which β-catenin was conditionally deleted in *Dmp1-Cre*-targeted osteogenic cells, including osteocytes and late osteoblasts (38). Consistent with previous reports (23), *Dmp1-Ctnnb1^CKO^* mice exhibited a marked reduction in bone mass, as revealed by micro-CT analysis of calvarial and femoral bone (Fig. 1A, D).

**Figure 1.**
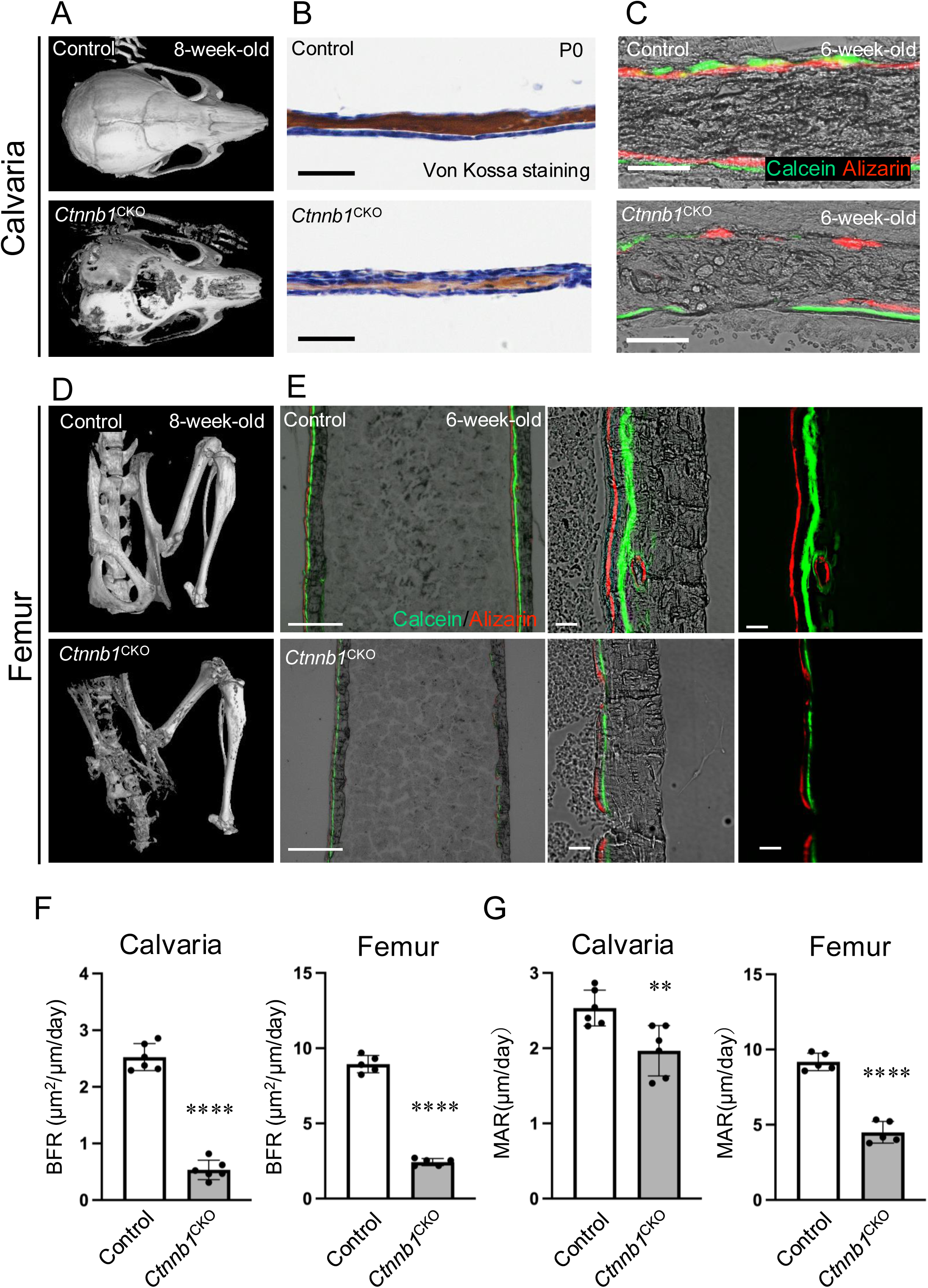
β-Catenin deficiency reduces bone formation *in vivo*. (A, D) Representative micro-CT images of the calvaria (A) and femur (D) from 8-week-old control and *Dmp1-Ctnnb1^CKO^* mice. (B) Von Kossa staining of the calvaria at postnatal day 0 (P0) showing decreased mineralized matrix in *Dmp1-Ctnnb1^CKO^* mice. Mineralized areas appear black, and nuclei are counterstained blue. Scale bars, 50 μm. (C, E) Calcein/alizarin double-labeling of the calvaria (C) and femur (E) in 6-week-old mice showing reduced bone formation in *Dmp1-Ctnnb1^CKO^* mice. Calcein and alizarin labeling are shown in green and red, respectively. Scale bars, 50 μm. Representative images from at least three mice per genotype are shown (A–E). (F, G) Quantification of bone formation rate per bone surface (BFR/BS; F) and mineral apposition rate (MAR; G) in calvarial and femoral bone. Data are presented as mean ± SD. Each data point represents an individual mouse. \*\**P < 0.01*; \*\*\*\**P < 0.0001* (two-tailed unpaired Student’s *t*-test). *n* ≥ 5 mice per group.

Von Kossa staining further revealed reduced mineralized matrix in *Dmp1-Ctnnb1^CKO^* calvariae at P0 (Fig. 1B). TRAP staining revealed increased osteoclast-associated staining in femoral and calvarial bone (Supplementary Fig. S1A–C). Calcein/alizarin double-labeling further showed significantly reduced mineral apposition and bone formation rates in both calvarial and femoral bones (Fig. 1C–G), indicating impaired bone formation accompanied by increased TRAP-positive staining.

To examine whether β-catenin deficiency affects cortical geometry and osteocyte organization during postnatal development, we analyzed femoral cross-sectional geometry at different anatomical locations (Fig. 2A, B). In control mice, the femoral cortex progressively transitioned from a circular to an elliptical cross-section between 2 and 8 weeks of age, reflecting changes in cortical geometry during postnatal growth (Fig. 2C). In contrast, β-catenin–deficient mice exhibited a more circular cross-section at 8 weeks of age, with significantly lower ellipticity indices at all three anatomical locations examined (Fig. 2B, D).

**Figure 2.**
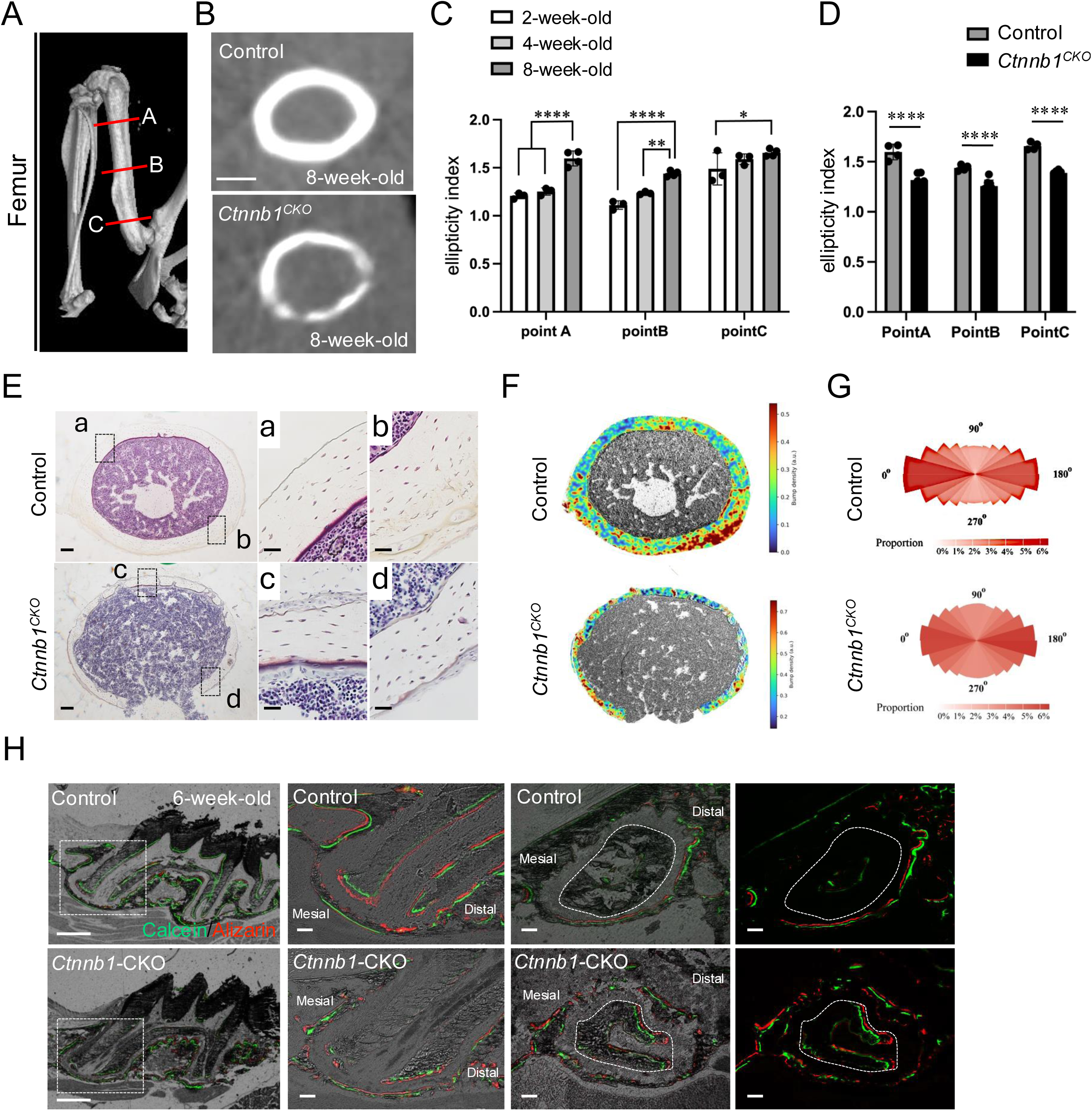
β-Catenin deficiency alters cortical bone geometry, osteocyte lacunar organization, and bone remodeling. (A) Three-dimensional micro-CT reconstruction of the femur from an 8-week-old control mouse. The red lines indicate the three anatomical locations (points A–C) used for cross-sectional analyses. (B) Representative micro-CT images of femoral transverse sections from 8-week-old control (upper) and *Dmp1-Ctnnb1^CKO^* (lower) mice. Femoral cross-sections are more circular in *Dmp1-Ctnnb1^CKO^* mice than in controls. Scale bars, 200 µm. (C, D) Quantification of the ratio of major to minor axes (ellipticity index) of femoral transverse sections obtained from micro-CT images at points A–C in littermate control mice at 2, 4, and 8 weeks (C) and in littermate control and *Dmp1-Ctnnb1^CKO^* mice at 8 weeks (D). Data are presented as mean ± SD. Each data point represents an individual mouse (*n* = 4 mice per group). The same data from the four 8-week-old littermate control mice are shown in (C) and (D) to enable age- and genotype-based comparisons, respectively. \**P* < 0.05; \*\**P* < 0.01; \*\*\*\**P* < 0.0001 (two-way ANOVA followed by Šidák’s multiple comparisons test). (E) Representative transverse sections of femoral cortical bone from control (upper) and *Dmp1-Ctnnb1^CKO^* (lower) mice at 8 weeks of age. Undecalcified resin-embedded specimens were stained with Villanueva bone stain to visualize mineralized and unmineralized matrix. Right panels show higher-magnification views of boxed areas (a–d). (F) Relative density maps of osteocyte lacunae in mid-diaphyseal cortical bone generated using kernel density estimation (KDE). Density values were normalized within each region of interest (ROI). Control cortices show pronounced regional heterogeneity in lacunar distribution, whereas β-catenin–deficient cortices display a more uniform distribution. (G) Orientation distribution of cortical microstructure. Rose plots display the proportion of oriented pixels within the cortical ROI. Controls show a clear predominant orientation, whereas β-catenin–deficient cortices exhibit a more uniform pattern. Representative results from three independent experiments are shown (E– G). (H) Representative sections of alveolar bone containing the first molar from 6-week-old mice, double-labeled with calcein and alizarin red (green and red, respectively). Control mice exhibit spatially organized bone formation associated with physiological mesial drift of the first molar, whereas *Dmp1-Ctnnb1^CKO^* mice show altered spatial patterns of fluorochrome labeling. Regions in white dashed boxes are shown at higher magnification (right). Representative images from three independent experiments are shown. Scale bars, 500 µm (left), 100 µm (right).

In control mice, osteocyte lacunae exhibited pronounced spatial heterogeneity with regionally dense and sparse areas, and their long axes were preferentially aligned in a consistent direction relative to the cortical surface, indicating an organized spatial distribution within cortical bone (Fig. 2E–G, Supplementary Fig. S2). In contrast, β-catenin–deficient bone displayed a more uniform lacunar distribution with less pronounced preferential alignment, suggesting disruption of osteocyte lacunar organization.

In the alveolar bone surrounding the first molar, control mice exhibited spatially organized patterns of bone formation associated with physiological mesial drift, whereas these patterns were altered in *Dmp1-Ctnnb1^CKO^* mice (Fig. 2H).

Together, these findings demonstrate that β-catenin deficiency is associated with altered bone remodeling, cortical geometry, and osteocyte organization in both long bones and craniofacial skeletal regions.

### β-Catenin deficiency disrupts osteocyte dendritic architecture in calvarial and femoral bone

RNA-seq analysis of osteocyte-enriched calvarial fractions from P7 *Dmp1-Ctnnb1^CKO^* and control mice identified differentially expressed genes associated with synapses, dendrites, and cell junctions (Fig. 3A, B). Gene Ontology (GO) enrichment analysis of 117 DEGs common across Fractions 3–5 revealed strong enrichment for terms related to synaptic structures, dendrites, and cell junctions (Fig. 3C). Functional annotation clustering also supported these findings, highlighting gene groups involved in cell junctions and cell projections (Fig. 3C). Although these transcriptomic signatures were obtained from osteocyte-enriched rather than purified osteocyte populations, they suggested that β-catenin deficiency affects molecular programs associated with cellular projections and intercellular organization.

**Figure 3.**
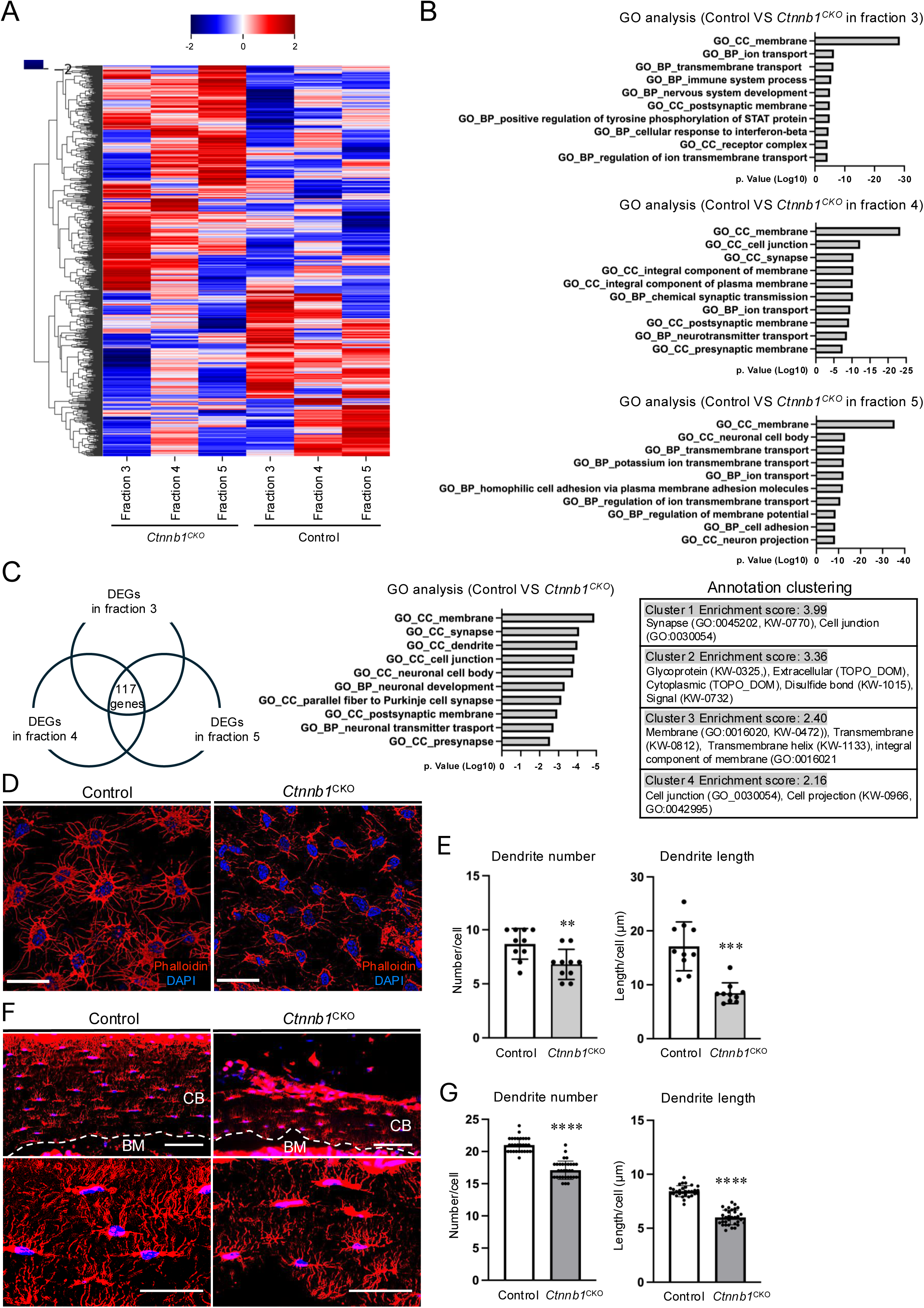
β-Catenin deficiency disrupts osteocyte dendritic architecture in calvarial and femoral bone. (A) Hierarchical clustering heatmap of differentially expressed genes (DEGs; |log₂FC| > 1, FDR < 0.05) identified in osteocyte-enriched Fractions 3–5 isolated from *Cre*-negative littermate control (*Ctnnb1^f/f^* or *Ctnnb1^f/w^*) and *Dmp1-Ctnnb1^CKO^* calvariae at P7. Red indicates higher relative expression; blue indicates lower relative expression. (B) Gene Ontology (GO) enrichment analysis of DEGs identified in each of Fractions 3–5. Enriched GO terms associated with biological processes (BP) and cellular components (CC) are shown. (C) Venn diagram showing the overlap of DEGs among Fractions 3–5 (left). GO enrichment analysis of 117 common DEGs across Fractions 3–5 reveals significant enrichment for terms related to synapses, dendrites, and cell junctions (middle). Functional annotation clustering further highlights enrichment for gene groups associated with synapses, cell junctions, and cell projections (right). (D) Representative images of whole-mount phalloidin staining of calvarial osteocytes at P0 showing reduced dendrite number and length in *Dmp1-Ctnnb1^CKO^* mice. F-actin is shown in red, and nuclei are counterstained with DAPI (blue). Scale bars, 20 μm. (E) Quantification of dendrite number per cell and mean dendrite length per cell in control and *Dmp1-Ctnnb1^CKO^* osteocytes. Quantification was performed on 10 randomly selected dendritic osteocytes per group, and the experiment was independently repeated three times with similar results. Data are presented as mean ± SD. \*\**P* < 0.01; \*\*\**P* < 0.001 (two-tailed unpaired Student’s *t*-test). (F) Representative fluorescence images showing osteocyte dendritic processes in the femoral cortical bone of 8-week-old control and *Dmp1-Ctnnb1^CKO^* mice. Upper panels show low-magnification views of the cortical bone, and lower panels show higher-magnification images highlighting osteocyte cell bodies and their dendritic processes. F-actin is shown in red, and nuclei are counterstained with DAPI (blue). White dashed lines indicate the boundary between cortical bone and bone marrow. CB, cortical bone; BM, bone marrow. Scale bars, 50 μm (upper panels) and 25 μm (lower panels). (G) Quantification of mean dendrite length and dendrite number per cell in femoral cortical bone. Both parameters were reduced in *Dmp1-Ctnnb1^CKO^* mice compared with controls. Approximately 30 osteocytes obtained from three mice per genotype were analyzed, with at least 10 osteocytes analyzed per mouse. Each data point represents an individual osteocyte. Data are presented as mean ± SD. Statistical comparisons were performed using a two-tailed unpaired Student’s *t*-test on pooled cell-level measurements. \*\*\*\**P* < 0.0001.

Whole-mount staining of calvarial bone at P0 confirmed that *Dmp1-Ctnnb1^CKO^* osteocytes had significantly fewer and shorter dendritic processes compared with controls (Fig. 3D, E). These abnormalities were observed in both superficial and deep osteocyte layers (Supplementary Fig. S3A). Moreover, connections between surface osteoblasts and underlying osteocytes were decreased (Supplementary Fig. S3B, C), suggesting reduced morphological contacts between these cell populations.

To determine whether these dendritic abnormalities were restricted to calvarial osteocytes, we further examined osteocyte morphology in femoral bone. Consistent with the calvarial findings, fluorescence imaging revealed reduced osteocyte dendritic projections in the femoral cortical bone of *Dmp1-Ctnnb1^CKO^* mice. Quantitative morphometric analysis confirmed significant reductions in both dendrite length and dendrite number compared with controls (Fig. 3F, G).

Together, these findings indicate that β-catenin deficiency reduces osteocyte dendrite number and length in both calvarial and femoral bone, supporting a role for β-catenin signaling in the organization of osteocyte dendritic architecture across distinct skeletal sites.

### β-Catenin deficiency alters Cx43 localization and intercellular dye transfer

Since osteocyte dendritic processes provide sites for intercellular communication through gap junctions, we examined Cx43, which is a major component of osteocyte gap junctions (8, 9). Immunofluorescence analysis revealed that in control osteocytes, Cx43 localized along dendritic projections, particularly at apparent intercellular contact sites, whereas its dendritic localization was markedly reduced in *Dmp1-Ctnnb1^CKO^* osteocytes, with immunoreactivity largely retained around the cell body (Fig. 4A). Quantitative analysis further revealed a significant reduction in the number of apparent osteocyte–osteocyte connections in *Dmp1-Ctnnb1^CKO^* mice (Fig. 4B).

**Figure 4.**
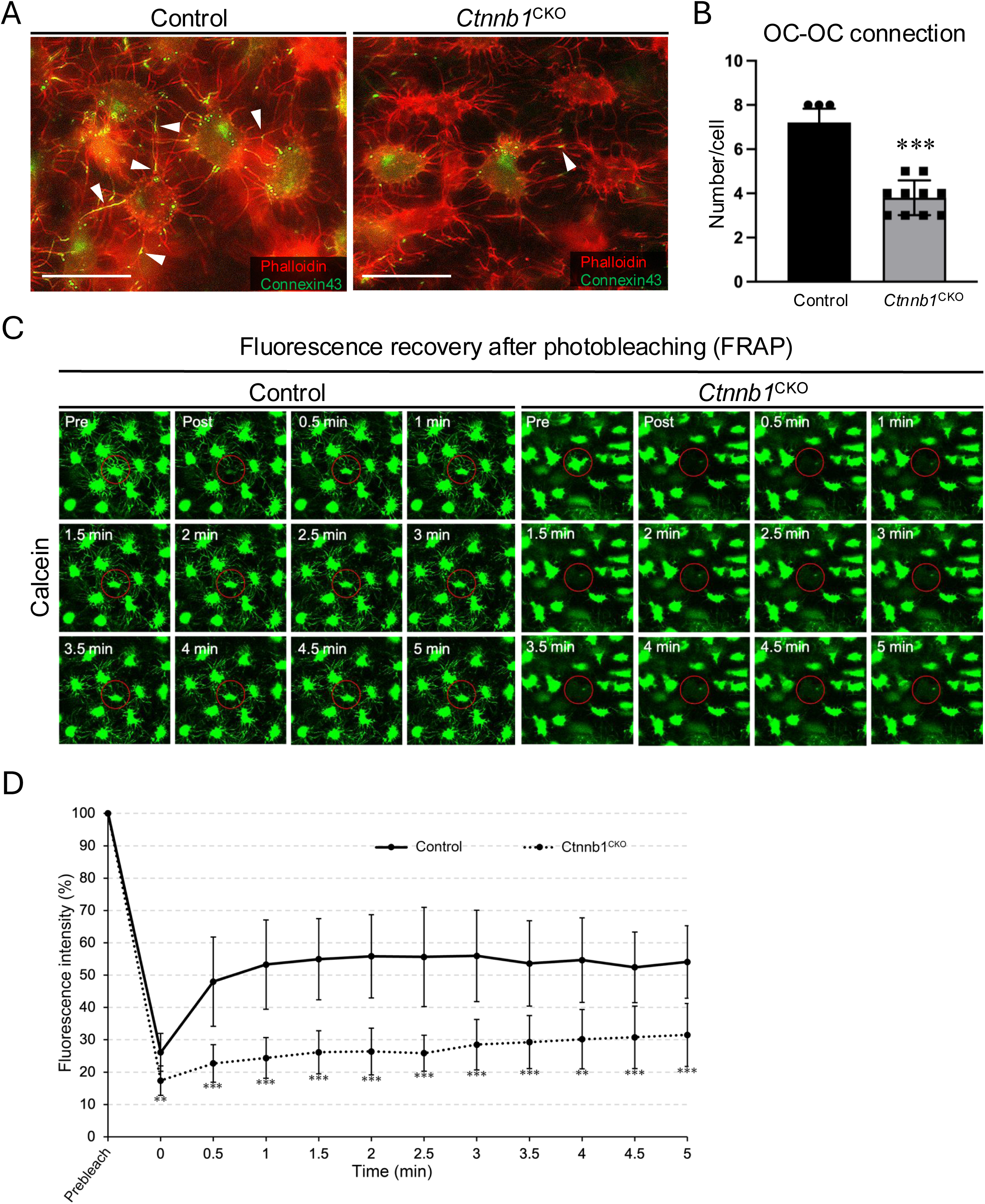
β-Catenin deficiency alters Cx43 localization and intercellular dye transfer in osteocytes. (A) Representative images of immunofluorescence staining for Cx43 in calvarial osteocytes at P0. F-actin and Cx43 are shown in red and green, respectively. In control mice, Cx43 is localized along dendritic processes, particularly at apparent intercellular contact sites (arrowheads), whereas in *Dmp1-Ctnnb1^CKO^* mice, Cx43 immunoreactivity is largely confined to the cell body (arrowheads). Scale bars, 25 μm. (B) Quantification of the number of apparent osteocyte–osteocyte (OC–OC) connections per cell in control and *Dmp1-Ctnnb1^CKO^* osteocytes. Quantification was performed on 10 randomly selected dendritic osteocytes per group, and the experiment was independently repeated three times with similar results. Data are presented as mean ± SD. \*\*\**P* < 0.001 (two-tailed unpaired Student’s *t*-test). (C) Representative fluorescence recovery after photobleaching (FRAP) images of calcein-loaded calvarial osteocytes at P5 showing fluorescence recovery in control osteocytes and attenuated recovery in *Dmp1-Ctnnb1^CKO^* osteocytes. Red circles indicate the photobleached regions of interest (ROIs). Images were acquired before and immediately after photobleaching and at 30-s intervals for 5 min. (D) Quantification of fluorescence recovery over time. Fluorescence intensities were normalized to the pre-bleach intensity (100%). Fluorescence recovery was monitored repeatedly in the same osteocyte, with one osteocyte analyzed per mouse. Six littermate control mice and seven *Dmp1-Ctnnb1^CKO^* mice were analyzed (n = 6 and 7 independent biological replicates, respectively). Data are presented as mean ± SD. \*\**P* < 0.01; \*\*\**P* < 0.001 (two-way ANOVA followed by Šidák’s post hoc test).

To assess intercellular dye transfer within the osteocyte network, we performed fluorescence recovery after photobleaching (FRAP) using calcein-loaded calvariae. FRAP analysis further showed rapid fluorescence recovery in control osteocytes, whereas recovery was markedly attenuated in *Dmp1-Ctnnb1^CKO^* cells, consistent with reduced intercellular dye transfer (Fig. 4C, D).

Together, the altered distribution of Cx43, reduced number of apparent intercellular connections, and attenuated fluorescence recovery suggest that β-catenin deficiency compromises osteocyte intercellular connectivity. Although these findings support a relationship between dendritic architecture and intercellular communication, the specific contribution of Cx43-dependent gap junctions to the observed reduction in dye transfer remains to be established.

#### Wnt/β-catenin signaling regulates osteocyte-like dendritic morphology in vitro

To directly assess the role of Wnt/β-catenin signaling in osteocyte dendritic organization, we cultured osteocyte-enriched cell fractions obtained from the third collagenase digestion of neonatal calvariae within three-dimensional type I collagen matrices. Compared with the first digestion fraction, these cells expressed higher levels of osteocyte-associated genes (*Sost*, *Phex*, *Ocn*, and *Dmp1*) (17) (Supplementary Fig. S4A) and developed fine, branching dendritic processes that closely resembled osteocyte morphology observed *in vivo*. E11/gp38, a marker associated with early osteocyte differentiation and dendritic elongation (39), was detected in dendrite-bearing cells (Supplementary Fig. S4B), further supporting the osteocyte-like identity of the cells analyzed in this assay.

For quantitative analyses, osteocyte-like cells were defined as cells extending at least three dendritic processes, each longer than 5 μm, from the cell body. Using this definition, we found that dendrite-bearing cells derived from *Dmp1-Ctnnb1^CKO^* mice displayed a significant reduction in both dendrite number and dendrite length compared with control cells (Fig. 5A, B).

**Figure 5.**
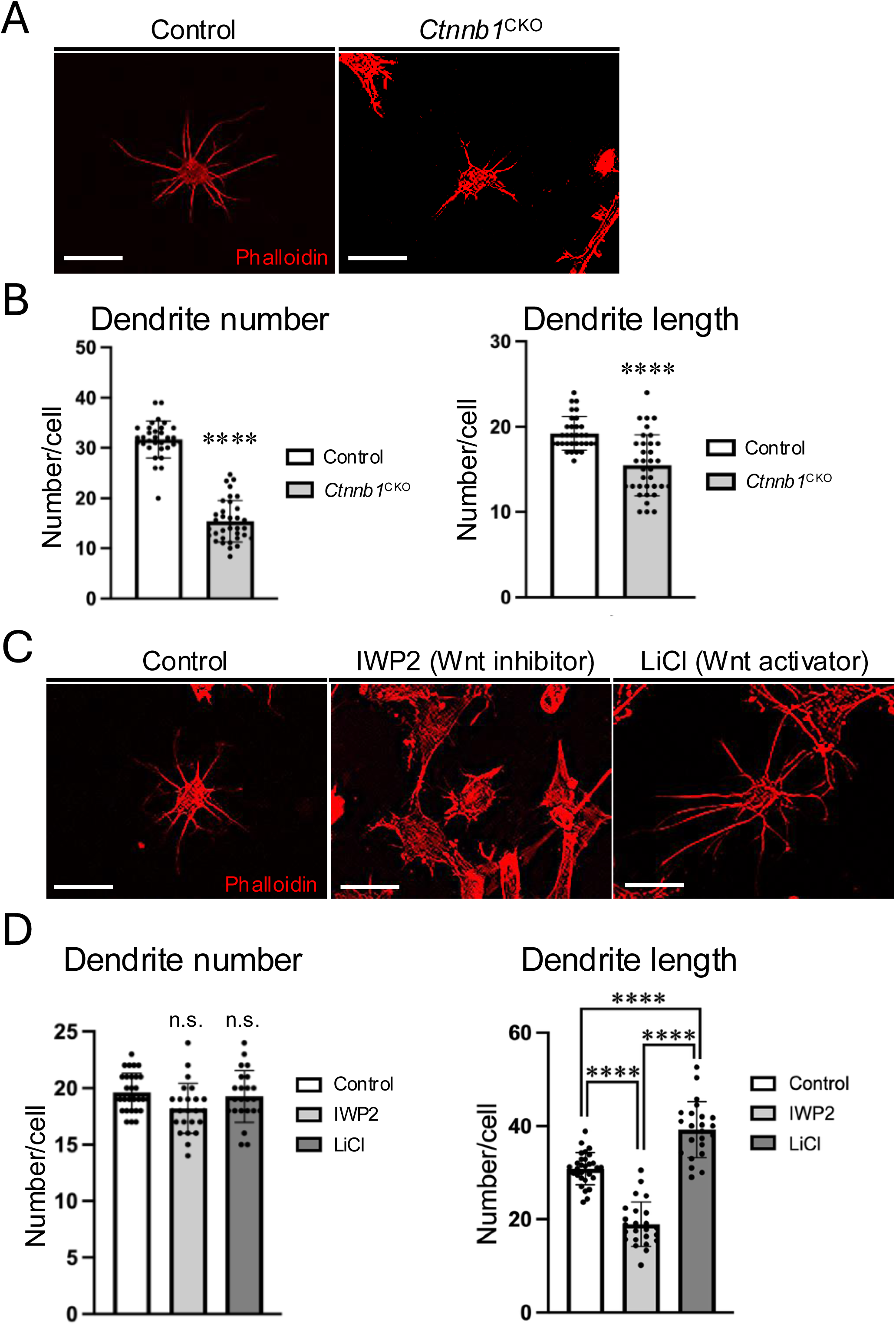
Wnt/β-catenin signaling regulates osteocyte dendritic morphology *in vitro*. (A) Representative fluorescence images of osteocyte-like cells derived from osteocyte-enriched calvarial fractions of control and *Dmp1-Ctnnb1^CKO^* mice cultured within three-dimensional type I collagen matrices for 7 days. Actin filaments were visualized by phalloidin staining (red). Scale bars, 25 µm. (B) Quantification of dendrite number per cell and mean dendrite length per cell in control and *Dmp1-Ctnnb1^CKO^* osteocyte-like cells. Both dendrite number and length were reduced in *Dmp1-Ctnnb1^CKO^* cells compared with controls. More than 30 randomly selected osteocyte-like cells per group were analyzed across three independent experiments. Each data point represents an individual osteocyte-like cell. Data are presented as mean ± SD. \*\**P* < 0.01; \*\*\*\**P* < 0.0001 (two-tailed unpaired Student’s *t*-test). (C) Representative fluorescence images of osteocyte-like cells derived from wild-type C57BL/6J mice, cultured within 3D collagen matrices, and treated with the Wnt secretion inhibitor IWP2 (10 µM), the Wnt/β-catenin signaling activator LiCl (1 mM), or vehicle alone. F-actin was visualized by phalloidin staining (red). Scale bars, 25 µm. (D) Quantification of dendrite number per cell and mean dendrite length per cell in these osteocyte-like cells. IWP2 reduced dendrite length, whereas LiCl increased dendrite length, without significantly altering dendrite number relative to vehicle-treated controls. More than 30 randomly selected osteocyte-like cells per group were analyzed across three independent experiments. Each data point represents an individual osteocyte-like cell. Data are presented as mean ± SD. \**P* < 0.05; \*\**P* < 0.01; \*\*\*\**P* < 0.0001 (one-way ANOVA followed by Tukey’s post hoc test); ns, not significant.

In osteocyte-like cells derived from wild-type C57BL/6J mice, pharmacological inhibition of Wnt ligand secretion with IWP2 (40)significantly reduced dendrite length, whereas treatment with LiCl, an inhibitor of GSK-3 activity (41), significantly increased dendrite length. Notably, neither treatment significantly altered dendrite number compared with vehicle-treated controls (Fig. 5C, D).

Together, these findings support a role for Wnt/β-catenin-associated signaling in the regulation of dendritic morphology in osteocyte-enriched cultures. The differential effects of genetic and pharmacological interventions on dendrite number and length further suggest that the regulation of dendritic process formation and elongation may involve partially distinct mechanisms.

#### Transcriptomic and pharmacological analyses implicate Cdc42-associated signaling in dendritic elongation

To further elucidate downstream effectors of Wnt/β-catenin signaling in osteocytes, we manipulated β-catenin activity using shRNA-mediated knockdown (*Ctnnb1^KD^*) and constitutively active β-catenin (*S33Y; Ctnnb1^CA^*). Efficient knockdown of *Ctnnb1* was confirmed by qPCR (Supplementary Fig. S5C). Both dendrite number and length were significantly reduced in *Ctnnb1^KD^* cells compared with controls. In contrast, *Ctnnb1^CA^* cells exhibited significantly increased dendrite length despite a modest but significant reduction in dendrite number (Fig. 6A, B). The reduction in dendrite length was reproduced using an independent shRNA targeting a distinct *Ctnnb1* sequence, without a significant change in dendrite number (Supplementary Fig. S5A, B). These findings further support a role for β-catenin-associated signaling in dendritic elongation and indicate that dendrite number and length respond differently to changes in β-catenin activity.

**Figure 6.**
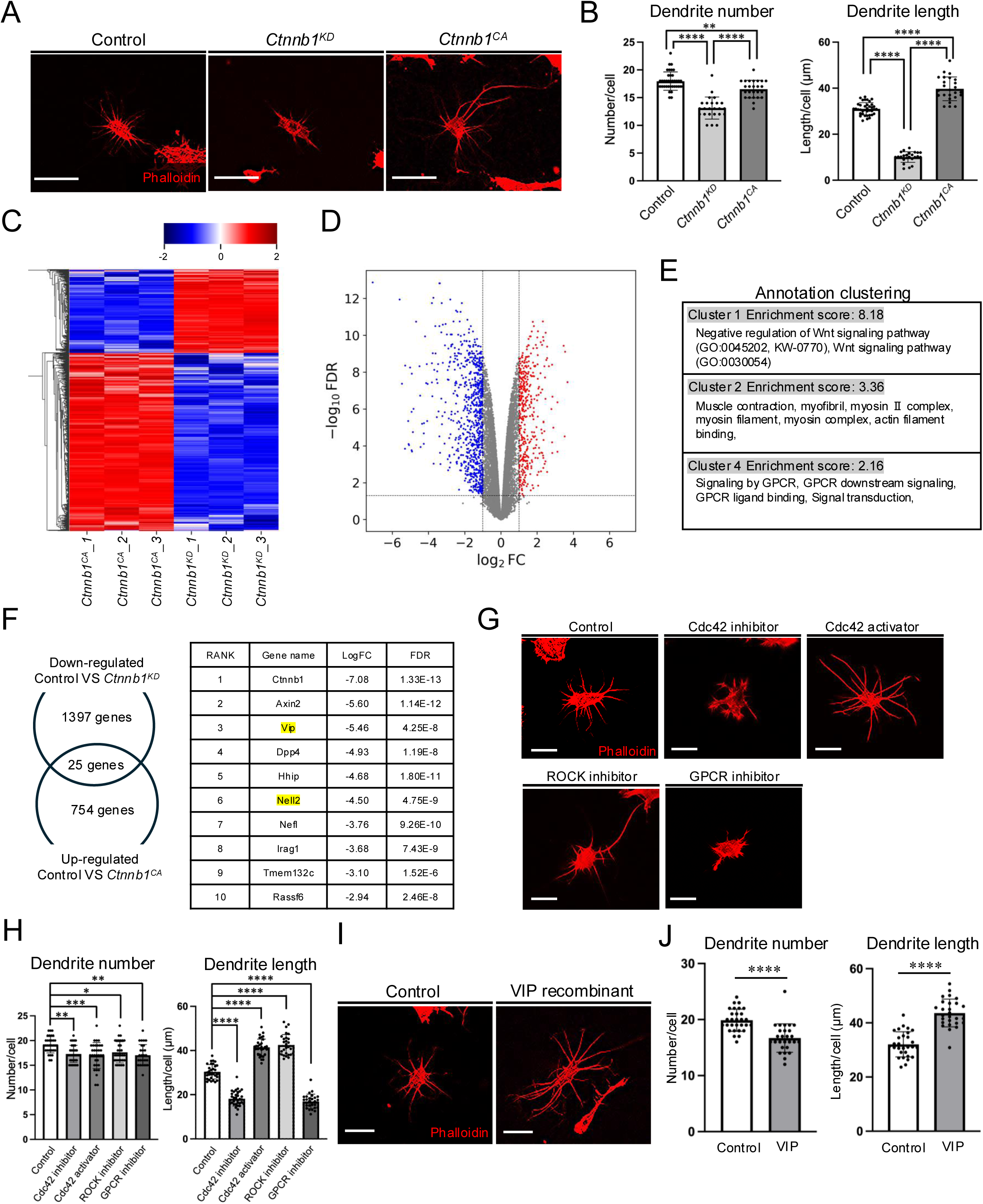
Transcriptomic and pharmacological analyses implicate Cdc42-associated signaling in osteocyte dendritic elongation. (A) Representative fluorescence images of osteocyte-like cells derived from wild-type C57BL/6J mice and transduced with a control vector (Control), *Ctnnb1* shRNA (*Ctnnb1^KD^*), or constitutively active β-catenin (*S33Y; Ctnnb1^CA^*) using adenoviral vectors and cultured within three-dimensional type I collagen matrices for 7 days. F-actin was visualized by phalloidin staining (red). Scale bars, 25 µm. (B) Quantification of dendrite number per cell and mean dendrite length per cell. Both dendrite number and length were reduced in *Ctnnb1^KD^* cells, whereas *Ctnnb1^CA^* cells exhibited increased dendrite length despite a reduction in dendrite number compared with controls. Quantification was performed on 30 randomly selected osteocyte-like cells per group, and experiments were independently repeated three times. Data are presented as mean ± SD. \*\**P* < 0.01; \*\*\*\**P* < 0.0001 (one-way ANOVA followed by Tukey’s post hoc test). (C) Hierarchical clustering heatmap showing standardized gene expression values in *Ctnnb1^CA^* and *Ctnnb1^KD^* cells. Three RNA-seq samples are shown for each condition. Red and blue indicate higher and lower relative expression, respectively. (D) Volcano plot of differentially expressed genes (DEGs) between *Ctnnb1^CA^* and *Ctnnb1^KD^* cells. The x-axis represents log₂ fold change, and the y-axis represents −log₁₀ FDR. Red, upregulated; blue, downregulated; gray, not significant. (E) Functional annotation clustering of DEGs highlighting functional categories related to Wnt signaling, cytoskeletal organization, and GPCR signaling. (F) Identification of genes reciprocally regulated between *Ctnnb1^CA^* and *Ctnnb1^KD^* cells. The Venn diagram shows the overlap between 1,397 genes downregulated following *Ctnnb1* knockdown and 754 genes upregulated following expression of constitutively active β-catenin, relative to the corresponding control condition. Twenty-five genes were common to both sets (left). The table shows the ten highest-ranked overlapping genes, including *Ctnnb1*, *Axin2*, *Vip*, and *Nell2* (right). (G) Representative fluorescence images of osteocyte-like cells derived from wild-type C57BL/6J mice cultured within 3D collagen matrices for 7 days and treated with the Cdc42-associated signaling inhibitor (ZCL278, 10 µM), Rac/Cdc42 activator (Rac/Cdc42 Activator II, 0.1 U/mL), ROCK inhibitor (Y-27632, 10 µM), Gαq/11 inhibitor (YM-254890, 1 µM), or vehicle. F-actin was visualized by phalloidin staining (red). Scale bars, 25 µm. (H) Quantification of dendrite number per cell and mean dendrite length per cell under each condition. Pharmacological inhibition of Cdc42-associated or Gαq/11-mediated signaling reduced dendrite length, whereas treatment with the Rac/Cdc42 activator or ROCK inhibitor increased dendrite length. More than 30 randomly selected osteocyte-like cells per group were analyzed across three independent experiments. Each data point represents an individual osteocyte-like cell. Data are presented as mean ± SD. \**P* < 0.05; \*\**P* < 0.01; \*\*\**P* < 0.001; \*\*\*\**P* < 0.0001 (one-way ANOVA followed by Tukey’s post hoc test). (I) Representative fluorescence images of osteocyte-like cells derived from wild-type C57BL/6J mice, cultured within 3D collagen matrices, and treated with recombinant vasoactive intestinal peptide (VIP; 5 nM) or vehicle alone. F-actin was visualized by phalloidin staining (red). Scale bars, 25 µm. (J) Quantification of dendrite number per cell and mean dendrite length per cell in wild-type osteocyte-like cells following VIP treatment. VIP treatment increased dendrite length while reducing dendrite number. More than 30 randomly selected osteocyte-like cells per group were analyzed, across three independent experiments. Each data point represents an individual osteocyte-like cell. Data are presented as mean ± SD. \*\*\*\**P* < 0.0001 (two-tailed unpaired Student’s *t*-test).

RNA-seq analysis of *Ctnnb1^KD^* and *Ctnnb1^CA^* cells identified distinct transcriptional profiles, with functional annotation clustering revealing enrichment of gene groups related to Wnt signaling, cytoskeletal organization, and GPCR signaling (Fig. 6C–E).

To identify candidate genes positively associated with β-catenin activity, we examined the overlap between genes downregulated following *Ctnnb1* knockdown and those upregulated following expression of constitutively active β-catenin. This analysis identified 25 common genes, including the Wnt-responsive gene *Axin2* and genes associated with extracellular signaling, such as *Vip* and *Nell2* (Fig. 6F).

Because Cdc42 is a key regulator of actin cytoskeletal dynamics and cellular protrusion formation, we hypothesized that it may contribute to β-catenin-associated dendritic regulation in osteocytes. Pharmacological inhibition of Cdc42-associated signaling or Gαq/11-mediated signaling reduced dendritic length and number, whereas treatment with a Rac/ Cdc42 activator or a ROCK inhibitor enhanced dendritic elongation (Fig. 6G, H). These pharmacological findings implicated Cdc42-associated cytoskeletal regulation in dendritic elongation and prompted us to investigate extracellular signaling factors identified in our transcriptomic analysis.

Given the reciprocal regulation of Vip following β-catenin manipulation and the enrichment of gene groups associated with GPCR signaling, we focused on VIP, a neuropeptide that signals through GPCRs (42), and examined the effects of recombinant VIP on osteocyte-like dendritic morphology. VIP treatment significantly increased dendrite length despite a reduction in dendrite number compared with vehicle-treated controls (Fig. 6I, J). This differential response suggests that VIP preferentially promotes dendritic elongation rather than increasing the number of dendritic processes.

#### VIP ameliorates dendritic elongation defects and increases Cdc42-GTP immunoreactivity

To determine whether modulation of Cdc42-associated signaling or VIP treatment could ameliorate the dendritic abnormalities caused by β-catenin deficiency, we treated *Dmp1-Ctnnb1^CKO^*-derived osteocyte-like cells with a Rac/Cdc42 activator or recombinant VIP. Both treatments markedly increased dendrite length in *Dmp1-Ctnnb1^CKO^* cells compared with vehicle-treated knockout cells (Fig. 7A, B). In contrast, neither treatment significantly increased dendrite number, indicating that the rescue effects were primarily associated with dendritic elongation rather than dendrite number.

**Fig. 7.**
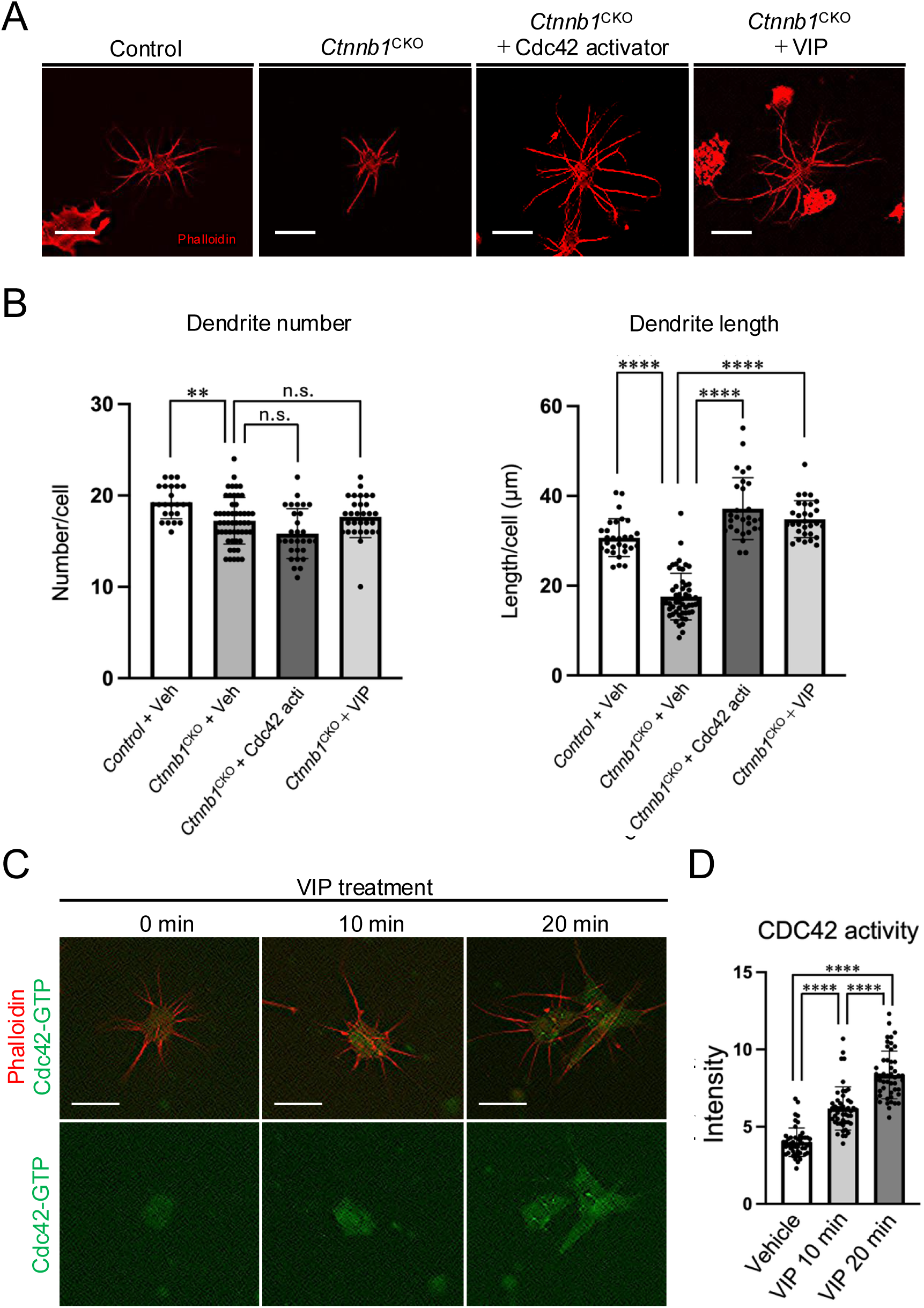
| VIP and Rac/Cdc42 Activator II ameliorate dendritic elongation defects in β-catenin-deficient osteocyte-like cells. (A) Representative fluorescence images of osteocyte-like cells derived from littermate control and *Dmp1-Ctnnb1^CKO^* mice and cultured within three-dimensional type I collagen matrices. Littermate control cells were treated with vehicle, whereas *Dmp1-Ctnnb1^CKO^* cells were treated with vehicle, Rac/Cdc42 Activator II (0.1 U/mL), or recombinant VIP (5 nM). F-actin was visualized by phalloidin staining (red). Scale bars, 25 µm. (B) Quantification of dendrite number per cell and mean dendrite length per cell under each condition. Treatment with either Rac/Cdc42 Activator II or VIP ameliorated the reduction in dendrite length in *Dmp1-Ctnnb1^CKO^* cells without significantly restoring dendrite number. Each data point represents an individual osteocyte-like cell. More than 30 randomly selected osteocyte-like cells per group were analyzed across three independent experiments. Data are presented as mean ± SD. \*\**P* < 0.01; \*\*\*\**P* < 0.0001 (one-way ANOVA followed by Tukey’s post hoc test); n.s., not significant. (C) Representative immunofluorescence images of GTP-bound Cdc42 (Cdc42-GTP) in osteocyte-like cells derived from wild-type C57BL/6J mice cultured within 3D collagen matrices following VIP stimulation for 0, 10, or 20 min. Upper panels show merged images of phalloidin-stained F-actin (red) and Cdc42-GTP immunoreactivity (green), whereas lower panels show the corresponding Cdc42-GTP staining alone. Scale bars, 25 µm. (D) Quantification of background-corrected mean Cdc42-GTP fluorescence intensity within the cell bodies of individual osteocyte-like cells following VIP stimulation. Cdc42-GTP immunoreactivity increased progressively at 10 and 20 min after VIP treatment. Each data point represents an individual osteocyte-like cell. More than 30 randomly selected osteocyte-like cells per group were analyzed across three independent experiments. Data are presented as mean ± SD. \*\*\*\**P* < 0.0001 (one-way ANOVA followed by Tukey’s post hoc test).

Given the similar effects of VIP and the Rac/Cdc42 activator on dendritic elongation, we next examined whether VIP stimulation promotes Cdc42 activation in osteocyte-like cells derived from wild-type C57BL/6J mice. Immunofluorescence analysis using an antibody recognizing GTP-bound Cdc42 revealed increased Cdc42-GTP immunoreactivity following VIP stimulation (Fig. 7C). Quantification demonstrated a time-dependent increase in Cdc42-GTP fluorescence intensity at 10 and 20 min after VIP treatment, with significantly higher immunoreactivity at 20 min than at 10 min (Fig. 7D). These findings provide evidence consistent with rapid Cdc42 activation following VIP stimulation in osteocyte-like cells.

Collectively, these results demonstrate that treatment with Rac/Cdc42 Activator II or VIP can ameliorate dendritic elongation defects in β-catenin-deficient osteocyte-like cells. The identification of *Vip* as a β-catenin-responsive gene, together with increased Cdc42-GTP immunoreactivity following VIP stimulation in wild-type osteocyte-like cells and the amelioration of dendritic elongation defects, implicates VIP-responsive Cdc42 signaling as a candidate mechanism linking β-catenin-associated signaling to the regulation of osteocyte dendritic architecture.

## Discussion

In this study, we demonstrate that β-catenin signaling contributes to the regulation of osteocyte dendritic architecture and intercellular connectivity. Using *Dmp1-Cre*-mediated *Ctnnb1* conditional knockout mice, we identified reductions in osteocyte dendrite number and length in both calvarial and femoral bone, accompanied by altered Cx43 localization and reduced intercellular dye transfer. Our *in vitro* analyses further revealed that VIP treatment and pharmacological activation of Rac/Cdc42-associated signaling ameliorated dendritic elongation defects in β-catenin-deficient cells without significantly restoring dendrite number. Together with the increase in Cdc42-GTP immunoreactivity following VIP stimulation, these findings implicate VIP-responsive Cdc42 signaling as a candidate mechanism regulating osteocyte dendritic elongation.

The Wnt/β-catenin pathway plays a crucial role in skeletal homeostasis and bone mechanotransduction. Previous studies have demonstrated that conditional deletion of β-catenin in *Dmp1-Cre*-targeted cells results in markedly reduced bone mass, primarily due to increased osteoclast-mediated bone resorption (23), whereas enhanced β-catenin signaling in osteocytes promotes bone formation (24). Mechanical loading has been shown to reduce osteocytic sclerostin expression (27), and genetic studies have implicated β-catenin signaling in skeletal responses to loading and unloading (28, 29, 43). However, the effects of β-catenin deficiency on skeletal adaptation vary depending on the genetic model and experimental loading conditions.

In the present study, β-catenin deficiency was accompanied by altered femoral cortical geometry, disorganized osteocyte lacunar distribution and orientation, and abnormal bone remodeling during physiological mesial drift of the first molar. These findings extend previous observations of altered bone mass to abnormalities in skeletal organization across anatomically distinct sites. However, such abnormalities may arise from changes in skeletal development and bone turnover and do not necessarily indicate defective mechanoadaptation.

An important extension of these findings is our observation that β-catenin deficiency disrupts osteocyte dendritic morphology in both calvarial and femoral bone. The quantitative reductions in dendrite number and length at both skeletal sites suggest that the contribution of β-catenin signaling to osteocyte dendritic organization is not restricted to a particular skeletal environment. These findings extend the established role of β-catenin in bone homeostasis to the regulation of the cellular architecture underlying osteocyte network organization. Neonatal calvariae were selected as the source of cells for *in vitro* experiments because they permit sequential enzymatic isolation of osteogenic cell populations and provide a practical system for investigating osteocyte-like dendritic morphology. Embedding these cells within 3D collagen matrices provides a spatial environment that permits dendritic processes to extend in multiple directions. Nevertheless, given the distinct developmental origins and mechanical environments of calvarial and long bones, whether the molecular mechanisms implicated in calvaria-derived cultures also operate in long-bone osteocytes remains to be determined.

Osteocytes sense mechanical stimuli through their extensive lacunocanalicular network (12, 18). Connexin-based channels, particularly those containing Cx43, contribute to the coordination of osteocyte responses through gap junction-mediated intercellular communication and hemichannel-mediated exchange of signaling molecules with the extracellular environment (9, 18, 44, 45). In *Ctnnb1*-deficient osteocytes, the redistribution of Cx43 from dendritic processes toward the cell body was accompanied by fewer apparent osteocyte–osteocyte connections and attenuated fluorescence recovery in FRAP assays. Given that gap junctions are normally established at intercellular contact sites, these observations suggest that disruption of dendritic architecture is accompanied by altered intercellular coupling. However, we did not directly assess Cx43 phosphorylation status or gap junction density, and the present experiments cannot distinguish whether altered Cx43 localization results directly from β-catenin deficiency or secondarily from changes in dendritic morphology. Thus, our findings support an association between dendritic organization and intercellular communication rather than establishing a direct causal relationship between these properties.

A notable finding of this study is the differential regulation of dendrite number and length. Wnt/β-catenin signaling has also been implicated in cytoskeletal remodeling and process extension in neuronal systems, raising the possibility that osteocytes and neurons utilize partially overlapping regulatory mechanisms. Previous transcriptomic studies have identified distinct gene expression programs associated with the osteoblast-to-osteocyte transition and osteocyte maturation (17, 30, 46, 47). Notably, genes associated with neuronal phenotypes have been identified in osteocyte-enriched populations (46), and (30) Wang et al. demonstrated that Sp7 regulates a neuronal gene expression program in osteocytes and that its downstream effector osteocrin promotes osteocyte dendritic organization. The enrichment of synapse- and dendrite-related gene categories in our *Ctnnb1*-deficient calvarial fractions is consistent with these observations at the functional annotation level. Nevertheless, differences in skeletal sites, developmental stages, cell isolation procedures, and cellular composition should be considered when comparing these transcriptomic profiles. Whether β-catenin-associated signaling intersects with the Sp7–osteocrin regulatory pathway remains to be determined.

In our 3D collagen culture system, genetic deletion of *Ctnnb1* reduced both dendrite number and length, whereas pharmacological modulation of Wnt-associated signaling predominantly affected dendrite length. Furthermore, shRNA-mediated knockdown of *Ctnnb1* also reduced both dendrite number and length, although the reduction in dendrite number was not reproduced using an independent shRNA. Notably, expression of constitutively active β-catenin increased dendrite length despite a modest but significant reduction in dendrite number. Similarly, VIP and Rac/Cdc42-associated stimulation ameliorated the reduction in dendrite length in β-catenin-deficient cells without significantly restoring dendrite number. These observations suggest that dendrite number may be influenced by additional regulatory mechanisms beyond those controlling dendritic elongation. Differences in the timing and extent of β-catenin manipulation may also contribute to the variable effects on dendrite number. Distinguishing the molecular mechanisms governing dendritic initiation, elongation, maintenance, and retraction remains an important challenge in osteocyte biology (7, 19). However, the endpoint morphometric analyses used in this study do not distinguish between process initiation, elongation, stabilization, and retraction.

Our transcriptomic analysis identified β-catenin-responsive gene groups associated with cytoskeletal organization and GPCR signaling, prompting us to investigate Cdc42-associated signaling. Cdc42 is a key regulator of actin cytoskeletal dynamics and neurite outgrowth (33). Activated Cdc42 can stimulate N-WASP-dependent activation of the Arp2/3 complex, promoting branched actin polymerization (34). Recent work has also implicated TRPV4–Cdc42-associated signaling in the regulation of actin dynamics and dendritic morphology in osteocytes (32). Consistent with these established cytoskeletal functions, pharmacological manipulation of Cdc42-associated signaling altered dendritic elongation in our osteocyte-enriched cultures. These findings implicate Cdc42-associated cytoskeletal regulation in osteocyte dendritic morphogenesis, although the precise downstream effectors and specificity of the pharmacological interventions remain to be established.

Among the candidate upstream regulators, VIP emerged as a potential link between β-catenin-associated transcriptional regulation and cytoskeletal remodeling. Vip was among the 25 genes downregulated following *Ctnnb1* knockdown and upregulated following expression of constitutively active β-catenin. VIP signals through GPCRs (42), and previous studies have demonstrated its ability to modulate neuronal dendritic morphology in a context-dependent manner (48, 49). In hippocampal neurons, VIP has also been implicated in the regulation of dendritic dynamics through modulation of Rho GTPase- and phosphoinositide 3-kinase-associated signaling (50). These observations raise the possibility that VIP-responsive signaling mechanisms involved in neuronal morphogenesis may also contribute to the regulation of osteocyte dendritic architecture. In our study, recombinant VIP enhanced dendritic elongation in osteocyte-like cells. Importantly, both VIP treatment treatment with Rac/Cdc42 Activator II ameliorated dendritic elongation defects in *Ctnnb1*-deficient cultures without significantly restoring dendrite number. The selective improvement in dendrite length reinforces the distinction between these morphological parameters and suggests that extracellular signaling through VIP may preferentially regulate dendritic extension.

Evidence consistent with a potential link between VIP signaling and Cdc42 activation was provided by the progressive increase in Cdc42-GTP immunoreactivity within 10–20 min of VIP stimulation in wild-type osteocyte-like cells. However, neither this observation nor the morphological rescue establishes that Cdc42 activation is required for VIP-induced dendritic elongation. Moreover, the reciprocal expression of Vip following β-catenin manipulation does not establish direct transcriptional regulation or a functional requirement for endogenous VIP.

Other β-catenin-responsive genes associated with extracellular signaling, including *Nell2*, may also contribute to dendritic regulation. Thus, rather than establishing a single linear Wnt–VIP–Cdc42 signaling axis, our findings support a model in which β-catenin-associated signaling influences dendritic architecture through a broader network of extracellular and cytoskeletal regulators, with VIP-responsive Cdc42 activation representing one candidate component.

Several limitations should be considered when interpreting these findings. The constitutive Dmp1-Cre model does not distinguish between developmental effects and the postnatal regulation of established osteocyte networks, and recombination in late osteoblasts may contribute to the observed phenotypes (38). Similarly, sequential enzymatic digestion of neonatal calvariae yields a heterogeneous cell population that may include osteoblasts, preosteocytes, osteocytes, and other bone- or marrow-associated cells. Although the expression of osteocyte-associated genes and E11/gp38 immunoreactivity (17, 39) supports the osteocyte-like identity of dendrite-bearing cells, these observations do not establish the purity of the isolated cell populations. Accordingly, the bulk transcriptomic profiles should be interpreted as reflecting osteocyte-enriched populations rather than purified osteocytes, and changes in cellular composition may contribute to the observed differences in gene expression. Moreover, morphometric analyses were restricted to cells meeting the morphological inclusion criteria and therefore do not necessarily capture changes in the entire cell population. Future studies using inducible genetic models and lineage-specific approaches would help resolve these issues. Although both sexes were included, the study was not powered to detect subtle sex-specific differences.

An important technical limitation concerns the assessment of Cdc42 activation. Because of the limited yield of primary osteocyte-enriched cells, obtaining sufficient cellular material for conventional biochemical assays, such as affinity pull-down assays for GTP-bound Cdc42, was technically challenging. We therefore employed an immunofluorescence-based approach that enabled the assessment of Cdc42-GTP immunoreactivity in individual cells while preserving their morphological context. Although this approach provides spatially resolved evidence consistent with Cdc42 activation, it does not directly quantify the ratio of GTP-bound to total Cdc42 or provide independent biochemical confirmation of activation. Complementary approaches, including Cdc42 activity biosensors or biochemical assays, would strengthen these findings.

The pharmacological interventions used in this study also have limitations. Although ZCL278 was initially characterized as an inhibitor of Cdc42–intersectin-associated signaling (35), subsequent studies have demonstrated that it can also act as a partial Cdc42 agonist (51). Rac/Cdc42 Activator II (EGF) acts through EGFR and may engage additional downstream signaling pathways. As target engagement was not directly verified for these pharmacological interventions in our osteocyte-enriched cultures, their morphological effects cannot be attributed exclusively to Cdc42. Selective genetic manipulation of Cdc42 will be required to establish its specific contribution to VIP-induced dendritic elongation. The receptor-mediated mechanisms linking VIP stimulation to Cdc42 activation also remain to be established.

Finally, the present study did not directly assess osteocyte responses to experimentally controlled mechanical loading. Although dendritic architecture and intercellular connectivity are integral components of the osteocyte mechanosensory system (7, 12, 18, 19), abnormalities in these properties do not establish impaired mechanosensitivity or mechanotransduction. Although our 3D collagen culture system provides a three-dimensional extracellular matrix environment that permits dendritic extension, it does not fully reproduce the spatial confinement of osteocyte processes within canaliculi, the interconnected lacunocanalicular network, or the mechanical environment of mineralized bone. Future studies combining controlled *in vivo* mechanical loading with experimental models that more closely recapitulate the lacunocanalicular environment will be required to determine whether β-catenin-dependent changes in dendritic architecture contribute to altered load-responsive osteocyte signaling and skeletal adaptation.

In summary, our findings identify β-catenin-associated signaling as an important regulator of osteocyte dendritic architecture across distinct skeletal sites and reveal accompanying alterations in intercellular connectivity. The differential regulation of dendrite number and length, together with the selective improvement in dendrite length following treatment with VIP or Rac/Cdc42 Activator II, implicates VIP-responsive Cdc42 signaling as a candidate mechanism underlying dendritic extension. These findings provide a framework for understanding the molecular regulation of osteocyte network architecture and its potential contribution to skeletal homeostasis.

## Data availability

All data supporting the findings of this study are available within the paper and its Supplementary Information files. Sequencing data have been deposited in the ZENDO database (https://zenodo.org/records/18216796) and publicly available. All numerical source data underlying the graphs and charts in the main and supplementary figures have been included as Supplementary Data files. Any additional raw data or analysis files generated during this study are available from the corresponding author upon reasonable request.

## Acknowledgments

We thank Yuki Okamoto, Gion Satomi and Mayumi Yoshimoto for the excellent care and maintenance of our mouse colony and for valuable assistance in the histological, molecular, and protein work.

## Author Contributions

S. Kusano, contributed to data acquisition, analysis, and interpretation, drafted the manuscript; T. Inubushi, contributed to conception and design, data acquisition, analysis, and interpretation, drafted and critically revised the manuscript; J. Sasaki, W. Deyang contributed to data acquisition, and analysis, critically revised the manuscript; H. Kurosaka, Satoshi Imazato critically revised the manuscript; H. Kamioka and T. Yamashiro contributed to data conception and design, critically revised the manuscript. All authors gave final approval and agreed to be accountable for all aspects of the work.

