## Supplementary figures for "Wnt/β-catenin signaling regulates osteocyte dendritic architecture and intercellular connectivity"

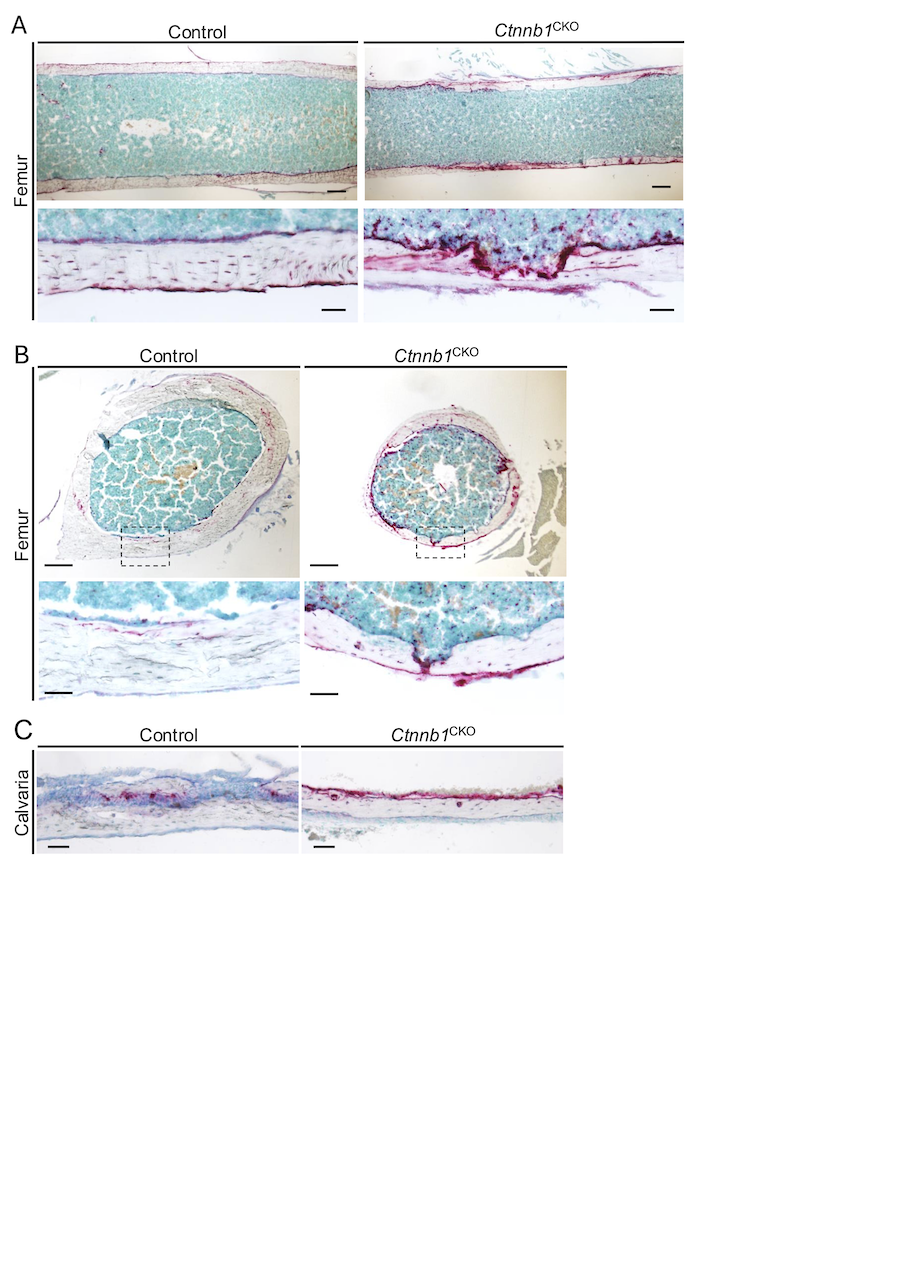

**Supplemental Figure S1: Increased TRAP staining in femoral and calvarial bone of *Dmp1-Ctnnb1^CKO^* mice.**

(A–C) TRAP staining of sagittal femoral (A), transverse femoral (B), and frontal calvarial (C) sections from control and *Dmp1-Ctnnb1^CKO^* mice. TRAP-positive staining is shown in red, with nuclei counterstained using methyl green. Increased TRAP-positive staining was observed in femoral and calvarial bone of *Dmp1-Ctnnb1CKO* mice compared with controls. Representative images from three independent experiments are shown. Scale bars, 200 µm (upper panels in A and B) and 50 µm (lower panels in A and B, and in C).

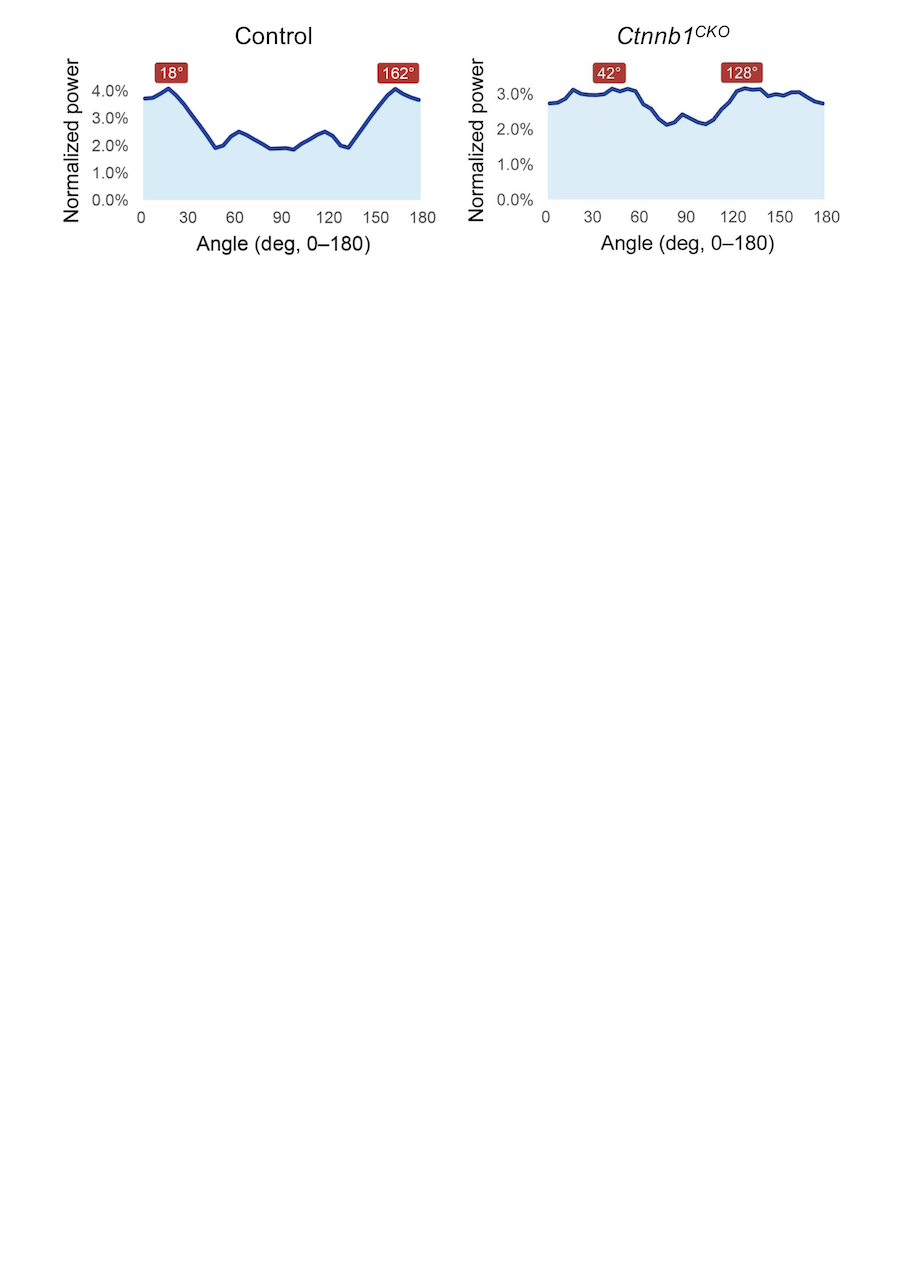

**Supplementary Figure S2.** **FFT-based analysis of cortical microstructural anisotropy in control and *Dmp1-Ctnnb1^CKO^* mice.**

Representative angular power spectra derived from two-dimensional fast Fourier transform (FFT) analysis of cortical bone images from control and *Dmp1-Ctnnb1CKO* mice. Normalized angular power is plotted as a function of orientation angle (0–180°). Red labels indicate the angles of selected peaks. Control bone exhibits more pronounced directional variation in angular power than β-catenin-deficient bone, consistent with reduced cortical microstructural anisotropy in the latter. The experiment was independently repeated three times with similar results.

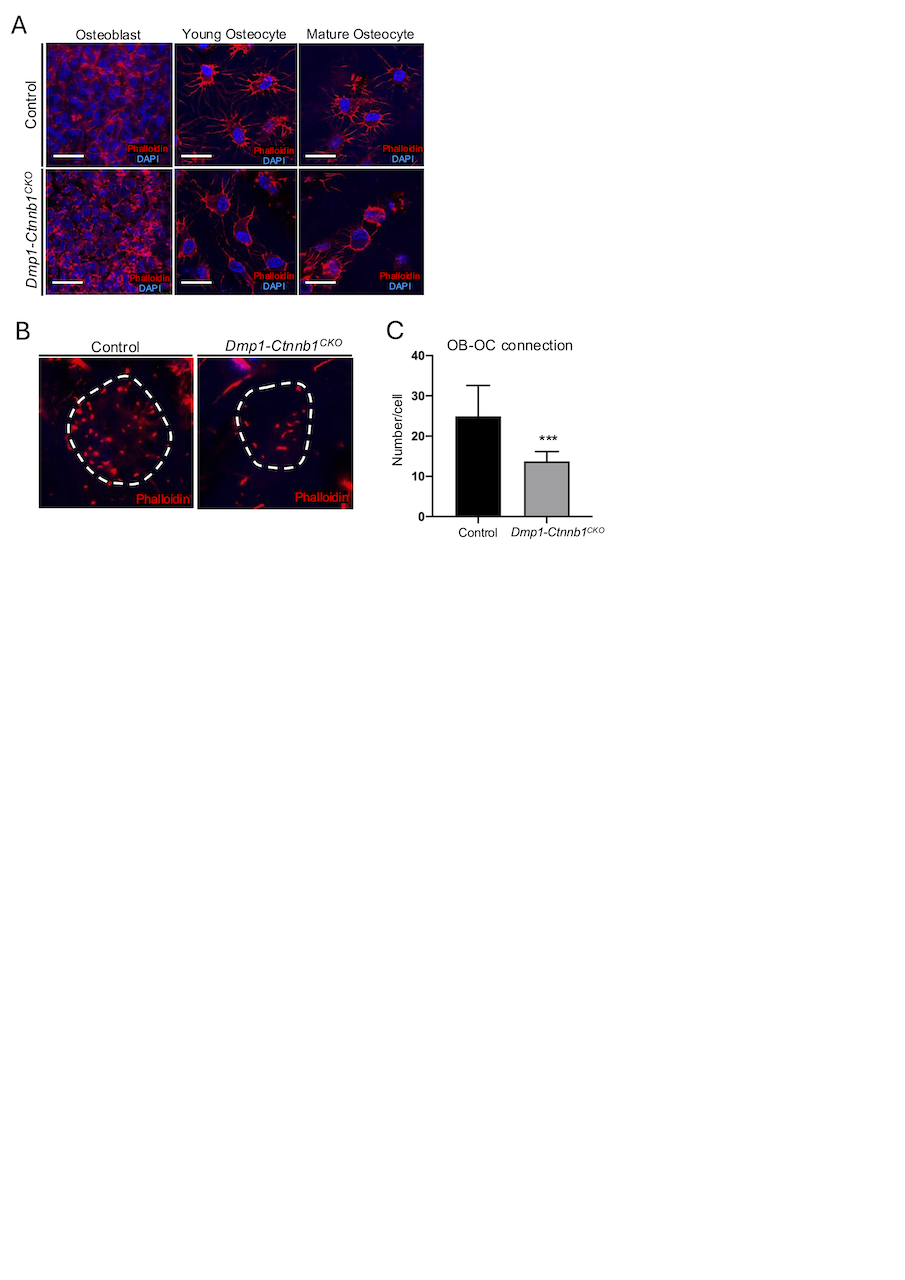

**Supplemental Figure S3: β-Catenin deficiency alters osteocyte dendritic morphology and reduces apparent osteoblast–osteocyte connections in calvarial bone.**

(A) Representative whole-mount fluorescence images of calvarial bone at postnatal day 0 (P0) from control (upper panels) and *Dmp1-Ctnnb1^CKO^* (lower panels) mice. The left panels show surface osteoblasts, the middle panels show underlying young osteocytes, and the right panels show osteocytes located in deeper bone layers. F-actin was visualized by phalloidin staining (red), and nuclei were counterstained with DAPI (blue). Scale bars, 20 μm. (B) Representative transverse fluorescence images of calvarial bone showing osteocyte processes associated with apparent contacts between osteoblasts and osteocytes. Red puncta within the white dashed outlines indicate osteocyte processes. The left and right panels show control and *Dmp1-Ctnnb1^CKO^* mice, respectively. (C) Quantification of the number of apparent osteoblast–osteocyte (OB–OC) connections per cell. Data from one representative experiment are shown, in which 10 randomly selected osteocytes per group were analyzed (n = 10 cells per group). The experiment was independently repeated three times with similar results. Data are presented as mean ± SD. ****P* < 0.001 (two-tailed unpaired Student’s *t*-test).

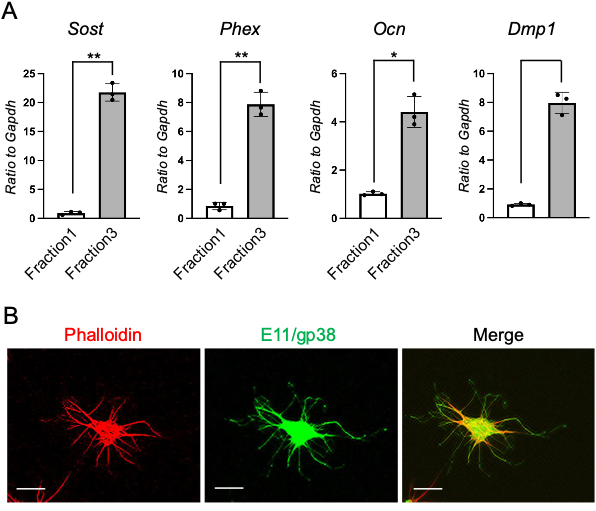

**Supplementary Figure S4. Expression of osteocyte-associated markers in calvarial cell fractions and three-dimensional collagen cultures.**

(A) Quantitative real-time PCR (qPCR) analysis of osteocyte-associated genes (*Sost*, *Phex*, *Ocn*, and *Dmp1*) in the first (Fr1) and third (Fr3) digestion fractions of primary calvarial cells. Gene expression levels were normalized to *Gapdh*. Each data point represents an independent biological replicate. Data are presented as mean ± SD (n = 3 biological replicates per fraction). *P* < 0.05; **P* < 0.01 (two-tailed unpaired Student’s *t*-test). (B) Representative fluorescence images of osteocyte-like cells derived from osteocyte-enriched calvarial fractions of wild-type mice and embedded within three-dimensional type I collagen matrices for 7 days. E11/gp38 immunoreactivity is shown in green, and F-actin was visualized by phalloidin staining (red). The merged image is shown in the right panel. Representative images from three independent experiments are shown. Scale bars, 25 μm.

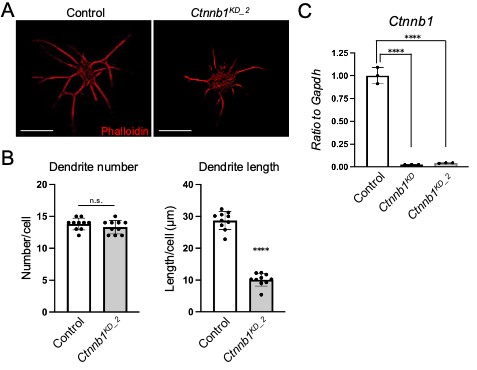

**Supplementary Figure S5. Validation of *Ctnnb1* knockdown and dendritic elongation defects using an independent shRNA targeting sequence.**

(A) Representative fluorescence images of osteocyte-like cells derived from osteocyte-enriched calvarial fractions of wild-type C57BL/6J mice. Cells were transduced with adenoviral vectors expressing either an independent shRNA targeting a distinct sequence of *Ctnnb1* (*Ctnnb1^KD_2^*) or a scrambled shRNA (Control), and subsequently embedded within three-dimensional type I collagen matrices. F-actin was visualized by phalloidin staining (red). Scale bars, 25 μm. (B) Quantification of dendrite number per cell and mean dendrite length per cell in control and *Ctnnb1^KD_2^* osteocyte-like cells. Dendrite length was significantly reduced in *Ctnnb1^KD_2^* cells, whereas dendrite number did not differ significantly between the two groups. Quantification was performed on 10 osteocyte-like cells per group across 3 independent experiments. Data are presented as mean ± SD. ****P* < 0.0001 (two-tailed unpaired Student’s *t*-test); ns, not significant. (C) Quantitative real-time PCR analysis of *Ctnnb1* expression in control, *Ctnnb1^KD^*, and *Ctnnb1^KD_2^* cells, confirming efficient knockdown using both shRNAs. Expression levels were normalized to *Gapdh*. Data are presented as mean ± SD (n = 3 biological replicates per group). ****P* < 0.0001 (one-way ANOVA followed by Tukey’s multiple comparisons test).

**Supplementary table 1 Primers for QPCR**

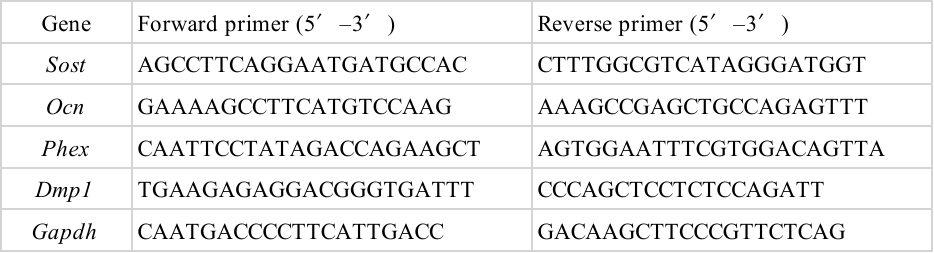
